# Decoding Genetic and Environmental Influences on Brain Areas through Multilayer Connectomics

**DOI:** 10.64898/2026.11.28.769848

**Authors:** Soibam Shyamchand Singh, Debika Ghosh, Pratika Jain, Nandini Chatterjee Singh, Arpan Banerjee, Dipanjan Ray

## Abstract

The human connectome is a complex, multiscale system comprising anatomically constrained white-matter tracts (structural connectivity; SC) and dynamic macroscale neural interactions (functional connectivity; FC). Traditional connectomic twin studies evaluate pair similarity using one-dimensional edge vector correlations or univariate graph metrics computed on isolated single-subject networks, discarding higher-order topological alignment and tensor-level relationships between twin connectomes. Here, we investigate the genetic architecture of human connectomes by formalizing each twin pair from the Human Connectome Project twin pairs (83 pairs, 166 individuals: 56 monozygotic, 27 dizygotic) as a two-layer multiplex network (Layer 1 = Twin A, Layer 2 = Twin B), evaluating SC–SC and FC–FC twin multiplexes independently. We combined multilayer network science, structural equation modeling, and spatial transcriptomics, and repeated every analysis in two parcellations (a 377-region Glasser-based atlas as the primary analysis and the 246-region Brainnetome atlas as a robustness check). First, we treated each twin pair as a two-layer multiplex and compared inter-twin similarity of network topology between zygosity groups. In the primary atlas, monozygotic twins showed greater FC edge overlap (median 0.405 vs. 0.335; *q*_FDR_ = 0.048), lower SC spectral network distance (Jensen–Shannon divergence 0.0117 vs. 0.0136; *q*_FDR_ = 0.046) and lower SC information loss on layer aggregation (*q*_FDR_ = 0.046). The Brainnetome atlas reproduced the direction and FDR-corrected significance of these effects (permutation p=0.012–0.017; q=0.046), and the MZ–DZ differences in every metric had the same sign in both atlases. Global nodal strength was not reliably heritable. Second, we built an SC–FC multiplex for each individual, detected communities with Louvain optimization, and fitted ACE models to each region’s community co-membership density. Additive genetic variance was low for most regions (median *a*^2^ = 0 in both layers and atlases) with a small number of regions showing moderate values. Regional maps were only partly reproducible across parcellations: in FC, right amygdala, medial temporal (parahippocampal/entorhinal) and insular regions ranked among the most heritable in both atlases, whereas SC regional profiles were atlas-dependent. Third, regional heritability maps were spatially correlated with Allen Human Brain Atlas expression; the genes tracking heritability were highly concordant across atlases (Spearman *ρ* = 0.56 for FC and 0.64 for SC), and FC heritability was associated with neuronal and synaptic gene sets in both atlases, whereas SC enrichment differed between atlases (synaptic signaling and nervous-system development vs. immune/microglial processes). These results indicate that genetic influence on multiplex brain topology is modest but detectable at the level of whole-network similarity, and that regional resolution of this influence depends on parcellation; regional and transcriptomic findings should be treated as exploratory pending replication in larger samples.

## 1 Introduction

Understanding how the human genome orchestrates macroscale brain organization is a central goal of modern systems neuroscience. The human connectome is fundamentally defined by two complementary modalities [1, 2]: structural connectivity (SC), which maps physical white-matter axonal pathways via diffusion magnetic resonance imaging (dMRI), and functional connectivity (FC), which captures synchronized blood-oxygen-level-dependent (BOLD) signal oscillations measured via functional MRI (fMRI). Historically, twin neuroimaging studies have evaluated connectome heritability by comparing twins using simplified, single-layer approaches—such as flattening upper-triangular adjacency matrices into 1D edge vectors for Pearson correlation or computing scalar graph metrics (e.g., global efficiency, clustering) independently for each individual prior to twin comparison [3, 4]. However, these approaches treat each twin as an isolated graph, discarding higher-order topological alignment, sub-network clustering redundancies, and inter-twin spectral divergence.

To capture the complex topological alignment between twin connectomes without discarding structural integrity, multilayer network science provides a rigorous mathematical framework [5, 6]. Rather than collapsing multi-modal data within a single subject, we formalize *the twin pair itself* as a two-layer multiplex network *M* = *{G*_1_*, G*_2_*}*, where *G*_1_ represents Twin A and *G*_2_ represents Twin B. By constructing SC-SC twin multiplexes and FC-FC twin multiplexes independently, this framework enables simultaneous quantification of global inter-twin information loss, multiplex divergence, and mesoscale community co-membership stability enforced by genetic identity.

A substantial twin literature shows that the organization of individual brain networks is under partial genetic control. Heritable variance has been reported for global and local properties of structural networks [7], for the cost-efficiency and topology of functional networks [8, 9], for multi-modal electrophysiological connectivity [10], and for the connectivity of network hubs [11]. Recent work has further demonstrated genetic influences on large-scale functional network organization and the heritability of resting-state network topology [3, 4]. However, critical gaps persist in network genetics: First, do the global topologies of the SC and FC networks of monozygotic (MZ) twins resemble each other more than those of dizygotic (DZ) twins, and does this differ by modality? Second, if genetic influence on multiplex organization exists, is it spread evenly across the cortex, or concentrated in particular regions? Community (modular) structure is a natural target for the latter question: modules constitute the mesoscale units in which segregation and integration are balanced [2, 12], and the identity of the module to which a region belongs can be summarized in a way that is comparable across individuals.

If genetic influence is regionally selective, the next question is which biological processes underlie it. The Allen Human Brain Atlas (AHBA) provides genome-wide expression profiles across the brain [13], and correlating expression with cortical maps has repeatedly linked large-scale brain organization to specific transcriptional programs [14–17]. Spatial dependencies in brain maps, however, require careful consideration when evaluating such associations [18]. Relating regional heritability to expression offers a route from a statistical decomposition of variance to candidate biological mechanisms.

Here we address these questions in the Human Connectome Project Young Adults (HCP-YA) twin sample [19]. Our analysis has three components. (i) *Inter-twin multiplex topology*: for each modality, we represent each twin pair as a two-layer multiplex (one layer per twin) and compare MZ and DZ pairs on multilayer overlap, spectral distance, reducibility, and clustering metrics. (ii) *Regional heritability of multiplex communities*: for each individual, we build an SC–FC multiplex, extract its community structure, and estimate ACE variance components for each region’s community co-membership density. (iii) *Transcriptomic correlates*: we correlate the resulting heritability maps with AHBA gene expression and perform pathway enrichment. Because regional results in network neuroscience are known to depend on the choice of parcellation, we ran every analysis in two atlases, the Glasser-based 377-region parcellation (primary) and the Brainnetome 246-region parcellation, and we report which findings are reproducible across both. We also report which effects survive multiple-comparison correction, and we flag explicitly which findings are exploratory.

## 2 Methods

### 2.1 Participants and data

We analyzed data from young adult twins in the Human Connectome Project [19]. The sample comprised 83 twin pairs (166 individuals): 56 MZ and 27 DZ pairs. Mean age was similar across groups (MZ: 29.4 *±* 2.9 years; DZ: 29.3 *±* 3.5 years). Structural connectivity matrices were derived from diffusion MRI and functional data from the first resting-state fMRI session (REST1), using region-averaged time series.

#### Diffusion MRI and structural connectivity

Diffusion-weighted images, gradient tables, *b*-value files, nodif brain masks and T1-weighted images were taken from the HCP-1200 young-adult release (1200-subject data, minimally preprocessed) and processed with MRtrix3 [20]. After conversion to MRtrix format, tissue response functions were estimated with the Dhollander algorithm, and fibre orientation distributions were computed with multi-shell multi-tissue constrained spherical deconvolution. Intensities were normalized across tissue compartments with *mtnormalise*. A five-tissue-type image was generated from the T1-weighted volume with 5ttgen (FSL), rigidly registered to the diffusion space using the mean *b* = 0 volume, and used to constrain tractography anatomically (ACT). Streamlines were seeded at the grey-matter/white-matter interface (5tt2gmwmi), generated with the following parameters— maximum length 250 mm, FOD amplitude cutoff 0.06, backtracking enabled, 10 million streamlines selected per subject—and weighted with SIFT2 to correct for streamline density bias [21]. Region-to-region structural connectivity was defined as the SIFT2-weighted streamline count between each pair of atlas parcels, yielding a weighted undirected adjacency matrix for each subject in each parcellation.

#### Resting-state fMRI and functional connectivity

Resting-state data were the preprocessed REST1 release from the HCP young-adult dataset [22], which includes minimal preprocessing and ICA-FIX denoising. For each subject and each parcellation, BOLD time series were averaged within each parcel to give one regional mean time series per region. FC was computed from these time series as described in Section 2.2.

Data were provided by the Human Connectome Project, WU-Minn Consortium. The original HCP data collection was approved by the Washington University Institutional Review Board (IRB#201204036), and all participants provided written informed consent. This study used both Open Access data and Restricted Data (twin status, exact age, and handedness). The access to the Restricted Data were approved to the principal investigator under the HCP Restricted Data Use Terms. In accordance with those terms, participants are identified in this manuscript only by study-specific codes, and no combination of published variables permits re-identification.

Brain regions were defined using two parcellations. The primary analysis used a 377-node parcellation based on the Glasser multimodal atlas (HCP-MMP1.0) [23], comprising 360 cortical areas and 17 subcortical nuclei (hereafter “HCP-377”). As a robustness check, all analyses were repeated on the same participants with the 246-region Brainnetome atlas [24] (210 cortical and 36 subcortical regions; hereafter “BN-246”), whose parcels are on average larger in the cortex and which samples subcortical structures (hippocampus, amygdala, thalamic subdivisions, basal ganglia) more finely. The two parcellations were processed with identical pipelines, thresholds and models. Each node was assigned to an anatomical subsystem (frontal, parietal, temporal, occipital, insular, limbic, or subcortical; the limbic lobe exists only in the Brainnetome labelling). Covariates were mean pair age, a twin-pair gender-concordance indicator, and handedness (pair mean and absolute pair difference); the node-level models used age and gender concordance only.

### 2.2 Network construction

For each individual, SC matrices were symmetrized, self-connections were set to zero, and negative values were removed. FC was quantified as pairwise Gaussian mutual information (MI) between regional time series, 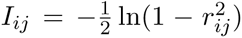, where *r_ij_* is the Pearson correlation and *|r_ij_|* was capped at 0.9999 for numerical stability. In both modalities, we retained only the strongest 10% of non-zero edges (weighted), thereby matching network density across layers and individuals and avoiding differences in topology driven by differences in connection densities.

### 2.3 Inter-twin multiplex topology (pair-level analysis)

For each modality separately, the two networks of a twin pair were stacked into a two-layer multiplex (layer 1 = twin A, layer 2 = twin B; categorical inter-layer coupling *ω* = 1) using *muxViz* [25]. We computed four pair-level metrics:

- **Average global overlapping (AGO)**: the average fraction of edges shared across the two layers (higher = more similar).
- **Jensen–Shannon divergence (JSD)**: a spectral distance between the two networks based on their von Neumann entropies (Rényi entropy of order *q* = 1) [26] (lower = more similar).
- **Relative information loss**: the percentage loss in multilayer structural quality when the two layers are merged into one (Ward hierarchical clustering of layers), a measure of structural reducibility [27] (lower = more redundant, i.e., more similar).
- **Multilayer clustering**: average global clustering coefficient of the multiplex.

Group differences between MZ and DZ pairs were tested with a nested-model ANCOVA (*F*-test comparing a model containing zygosity plus covariates with a covariates-only model). Because pair-level metrics are not expected to be normally distributed, we also computed permutation *p*-values from 5000 random reassignments of zygosity labels. Covariate-adjusted values (residuals of the covariates-only model plus the grand mean) are used for visualization, and 95% confidence intervals for group medians were obtained by bootstrapping (2000 resamples). Permutation *p*-values were corrected across all eight tests (four metrics *×* two modalities) using the Benjamini–Hochberg false-discovery-rate (FDR) procedure [28], and we report FDR-adjusted *q*-values.

### 2.4 Heritability of global network strength

As a global phenotype, we computed each individual’s mean nodal strength in the SC and FC networks. After regressing out covariates and standardizing, we fitted univariate ACE structural equation models in OpenMx [29] with the CSOLNP optimizer and multiple random restarts. The model decomposes phenotypic variance into additive genetic (*a*^2^), shared environmental (*c*^2^) and unique environmental (*e*^2^) components [30, 31]. Under this model, the expected twin covariance is *a*^2^ + *c*^2^ for MZ pairs and ½*a*^2^ + *c*^2^ for DZ pairs:

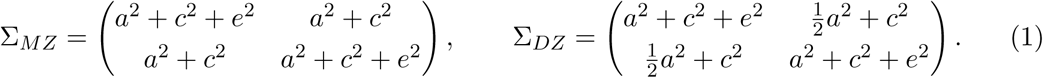

The reduced AE model (with *c* fixed to zero) was compared with the full ACE model using a likelihood-ratio test (LRT). Falconer’s formula [32] was implemented as a fallback in case of non-convergence, but was not required.

### 2.5 Multiplex community structure and nodal co-membership

For each individual, we constructed a two-layer SC–FC multiplex with the supra-adjacency matrix

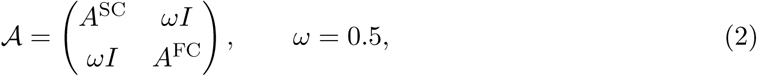

where *I* is the identity matrix that couples each region to its own replica in the other layer. Communities in the supra-graph were detected with the Louvain algorithm [33] as implemented in *igraph*. Each region therefore receives a module label in each layer, with the possibility that a region’s SC and FC module assignments differ [34].

For each region *i* in layer *ℓ*, we defined a binary *co-membership vector* over the other *N −*1 = 376 regions, whose *j*-th element is 1 if *j* belongs to the same module as *i* in layer *ℓ*. The mean of this vector, the *co-membership density*

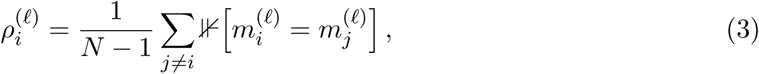

is the fraction of the brain that is co-assigned with region *i*, and was used as the quantitative phenotype for heritability analysis. To describe similarity of the whole co-membership pattern in each twin pair we additionally computed, for each region and layer, the Jaccard distance and the normalized variation of information (VI/joint entropy) between the co-member vectors of the two twins [35].

We fitted ACE models (as above, covariates age and gender concordance regressed out) to 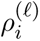 separately for each of the 377 regions and for each layer (754 models), and compared the ACE with the AE model by LRT. Regions were ranked by *a*^2^ and grouped by anatomical subsystem.

### 2.6 Transcriptomic analysis

Regional gene expression was obtained from the AHBA [13] with *abagen* [36], using bidirectional left–right mirroring, an intensity-based filtering threshold of 0.5, and differential-stability probe selection, and was mapped to the 377-region atlas. Expression estimates were obtained for 360 regions and 15,633 genes; the remaining 17 regions had no expression estimate and were excluded. For BN-246, expression was obtained for all 246 regions and the same 15,633 genes, and the identical correlation and enrichment procedure was applied. For each layer, we computed the Spearman correlation between each gene’s expression and the regional *a*^2^ map across regions. We defined the query set as the genes in the top 5% of correlation coefficients (i.e., those whose expression is most positively associated with heritability), ordered by *ρ*, and tested them for over-representation of Gene Ontology (Biological Process, Cellular Component) [37], KEGG, Reactome and WikiPathways terms with *g:Profiler* [38], excluding electronic annotations and applying Benjamini–Hochberg FDR correction (threshold 0.05).

### 2.7 Cross-parcellation robustness analyses

Robustness was evaluated at three levels. (i) *Pair-level metrics*: for each of the eight MZ–DZ comparisons we compared the direction (sign) of the difference in adjusted medians and the permutation *p*- and *q*-values between atlases. To express effects on a common scale we computed the “MZ similarity advantage”, the percentage difference of the MZ median from the DZ median, signed so that positive values mean MZ pairs are more similar. Because both atlases are applied to the same 83 twin pairs, the two sets of tests are not independent, and we therefore did not combine their *p*-values. (ii) *Regional heritability*: because the nodes of the two atlases are not in one-to-one correspondence, regional results were compared qualitatively by anatomical region (e.g., amygdala, medial temporal cortex, insula) and by lobe-level averages of *a*^2^, rather than by node-wise correlation. (iii) *Transcriptomic level*: for each layer, we computed the Spearman correlation between the gene-wise *ρ* vectors from the two atlases (15,633 genes shared), and tested the overlap of the top-5% query gene sets with a hypergeometric test.

### 2.8 Software

Analyses were performed in R (version 4.6.0) with the packages *muxViz* (version 3.1), *OpenMx* (version 2.22.11), *igraph* (version 2.3.3), *tidyverse* (version 2.0.0), *gprofiler2* (version 0.2.4) and *ggplot2* (version 4.0.3), and in *Python* (version 3.11.9) with *abagen* (version 0.1.3). Random seeds were fixed (42) for bootstrapping and community detection.

## 3 Results

Unless stated otherwise, Sections 3.1–3.4 report the primary analysis in the HCP-377 parcellation; Section 3.5 reports the Brainnetome (BN-246) replication, and full BN-246 results are in the Supplementary Information.

### 3.1 Monozygotic twins share more similar multiplex topology

We first asked whether the SC and FC networks of MZ twins are more similar than those of DZ twins, using the twin-pair multiplex metrics (Figure 1A–E; Table 1). In the FC layer, MZ pairs showed significantly higher edge overlap than DZ pairs (adjusted median AGO 0.405 vs. 0.335; *F* = 6.26, permutation *p* = 0.014, *q*_FDR_ = 0.038; Figure 1A). In the SC layer, MZ pairs showed lower spectral network distance (JSD 0.0117 vs. 0.0136, i.e. 14% lower; *F* = 7.35, *p* = 0.009, *q*_FDR_ = 0.037; Figure 1B) and lower relative information loss upon aggregating the two twins’ layers (0.200% vs. 0.236%, 15% lower; *F* = 7.23, *p* = 0.009, *q*_FDR_ = 0.037; Figure 1C). FC network distance showed the same direction and a larger relative difference (0.102 vs. 0.135, 24% lower in MZ; *p* = 0.022, *q*_FDR_ = 0.045; Figure 1D), and therefore also survived correction. FC information loss showed a weaker trend (*p* = 0.066, *q*_FDR_ = 0.106). SC edge overlap and multilayer clustering in both modalities did not differ between zygosity groups (all *q*_FDR_ *>* 0.20).

**Figure 1:**
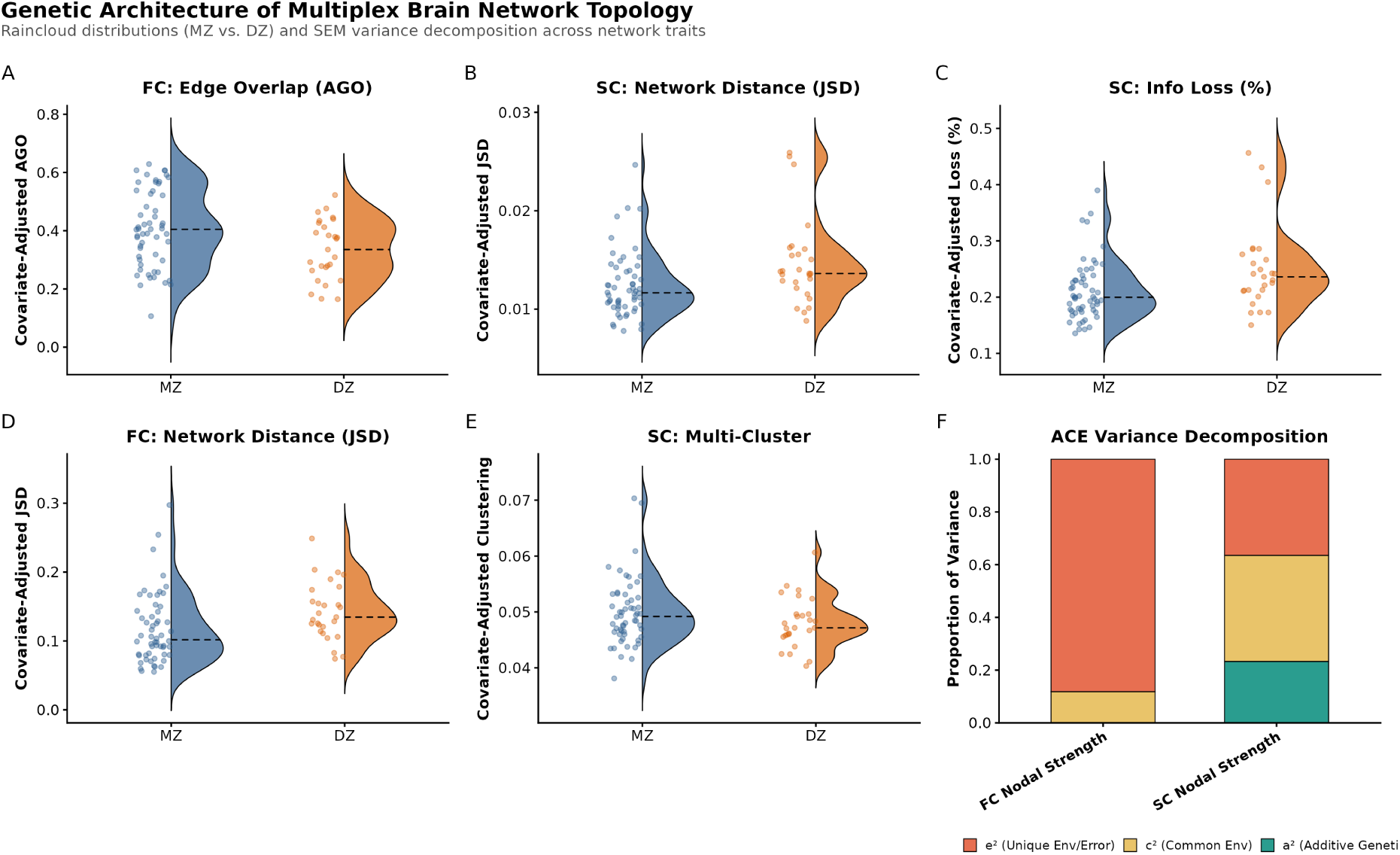
Genetic architecture of multiplex brain network topology. (A–E) Covariate-adjusted twin-pair similarity metrics for monozygotic (MZ, blue) and dizygotic (DZ, orange) pairs: (A) FC edge overlap (AGO); (B) SC network distance (JSD); (C) SC information loss (%); (D) FC network distance (JSD); (E) SC multilayer clustering. Half-violin plots represent the distributions of the similarity metrics, individual points represent twin pairs, and dashed horizontal lines indicate group medians. (F) ACE variance decomposition of mean nodal strength in the FC and SC networks (green, *a*^2^; yellow, *c*^2^; red, *e*^2^). Sample: 56 MZ and 27 DZ pairs.

**Table 1:** MZ vs. DZ differences in twin-pair multiplex metrics. Covariate-adjusted medians with bootstrap 95% confidence intervals; *F* from nested ANCOVA; *p*_perm_ from 5000 permutations; *q*_perm_ Benjamini–Hochberg adjusted across the eight tests. Bold: *q <* 0.05.

| Modality | Metric | MZ median [95% CI] | DZ median [95% CI] | *F* | *p*<sub>perm</sub> | *q*<sub>perm</sub> |
|---|---|---|---|---|---|---|
| FC | AGO | 0.405 [0.370, 0.426] | 0.335 [0.279, 0.393] | 6.26 | 0.014 | **0.038** |
| FC | JSD | 0.102 [0.093, 0.124] | 0.135 [0.123, 0.154] | 5.29 | 0.022 | **0.045** |
| FC | Info loss (%) | 1.70 [1.450, 1.989] | 2.15 [1.963, 2.369] | 3.53 | 0.066 | 0.106 |
| FC | Multi-cluster | 0.108 [0.100, 0.116] | 0.109 [0.095, 0.121] | 0.06 | 0.804 | 0.804 |
| SC | AGO | 0.718 [0.711, 0.734] | 0.710 [0.690, 0.738] | 0.93 | 0.343 | 0.392 |
| SC | JSD | 0.0117 [0.011, 0.012] | 0.0136 [0.013, 0.015] | 7.35 | 0.009 | **0.037** |
| SC | Info loss (%) | 0.200 [0.188, 0.215] | 0.236 [0.213, 0.260] | 7.23 | 0.009 | **0.037** |
| SC | Multi-cluster | 0.049 [0.048, 0.051] | 0.047 [0.046, 0.049] | 1.95 | 0.167 | 0.223 |

In summary, all three metrics that showed a zygosity effect (AGO, JSD and information loss) were shifted in the expected direction in MZ relative to DZ pairs in at least one modality, and four of the eight tests survived FDR correction. The pattern was modality-dependent: edge-level overlap (AGO) discriminated zygosity in FC but not in SC, whereas spectral distance (JSD) did so in both modalities, and reducibility (information loss) did so in SC. All effects were of modest size, and confidence intervals of MZ and DZ medians overlapped for several metrics (Table 1). Reproduction of these effects in a second parcellation is described in Section 3.5.

### 3.2 Global nodal strength shows no reliable heritability at this sample size

ACE modeling of mean nodal strength (Figure 1F) yielded, for SC, *a*^2^ = 0.23, *c*^2^ = 0.40, *e*^2^ = 0.36 and, for FC, *a*^2^ = 0, *c*^2^ = 0.12, *e*^2^ = 0.88. Dropping the shared-environment component did not significantly worsen model fit in either modality (LRT *p* = 0.22 for SC and *p* = 0.28 for FC), so the AE model was preferred by the model-selection rule. Because the parameter estimates displayed in Figure 1F are those of the full ACE model and the confidence intervals of *a*^2^ and *c*^2^ are expected to be wide with 83 pairs, we do not interpret these numbers as evidence for or against heritability of global strength. They mainly indicate that most variance in FC strength is attributable to unique environment and measurement error.

### 3.3 Heritable community architecture is concentrated in a few regions (HCP-377)

We next characterized the regional distribution of genetic influence on multiplex community structure. Across individuals, the SC layer typically contained smaller communities than the FC layer (mean co-membership density 0.135 for SC vs. 0.336 for FC), and the number of distinct modules per individual in the SC–FC supra-graph ranged from 6 to 15. Twin-pair dissimilarity of co-membership vectors was slightly lower for MZ than DZ pairs in descriptive terms (SC: normalized VI 0.680 vs. 0.711, Jaccard distance 0.462 vs. 0.491; FC: VI 0.907 vs. 0.923, Jaccard 0.649 vs. 0.654), and was substantially higher in FC than in SC, suggesting that FC community assignments are less stable within pairs. These distances are reported descriptively; they were not formally tested.

Regional additive genetic variance in co-membership density was low overall (Table 2). The median *a*^2^ was zero in both layers, and 272 of 377 regions in SC and 220 of 377 in FC had *a*^2^ *<* 0.01; unique environment (and error) accounted for 94.5% (SC) and 89.1% (FC) of variance on average. However, the distribution had a heavy right tail:29 regions in SC and 40 regions in FC had *a*^2^ *>* 0.2, and 16 (SC) and 13 (FC) exceeded 0.3. In the SC layer, the clear majority of regions (roughly two-thirds) were pinned at the lower bound of the ACE model (*a*^2^ *≈* 10*^−^*^8^), reflecting an inability of the model to distinguish additive genetic variance from zero for those regions rather than a positive estimate; the reported lobe means below therefore include these boundary-hitting regions.

**Table 2:** Distribution of regional ACE estimates for community co-membership density. Top: means (medians) of the ACE components across all 377 regions, and the number of regions with *a*^2^ *>* 0.2. Bottom: mean *a*^2^ by anatomical subsystem. Means include regions at the model’s lower bound (*a*^2^ *≈* 10*^−^*^8^); see Limitations.

| Layer | *a*<sup>2</sup> | *c*<sup>2</sup> | *e*<sup>2</sup> | Regions with *a*<sup>2</sup> > 0.2 | Regions with *a*<sup>2</sup> < 0.01 |  |
|---|---|---|---|---|---|---|
| SC | 0.039 (0.000) | 0.016 (0.000) | 0.945 (0.991) | 29 | 272 |  |
| FC | 0.063 (0.000) | 0.046 (0.000) | 0.891 (0.910) | 40 | 220 |  |
| Mean *a*<sup>2</sup> | Frontal (130) | Parietal (98) | Temporal (90) | Occipital (24) | Insular (16) | Subcortical (19) |
| SC | 0.041 | 0.044 | 0.044 | 0.007 | 0.039 | 0.022 |
| FC | 0.077 | 0.038 | 0.068 | 0.001 | 0.120 | 0.100 |

The most heritable regions differed between layers (Figure 2). In the SC layer, the top 20 regions were all in a narrow band (*a*^2^ = 0.28–0.35) and were dominated by two territories: orbitofrontal and ventromedial prefrontal cortex (left pOFC, OFC, area 25, s32, 10pp, 10v) and posteromedial parietal cortex (right 7m, d23ab, 31pv, 31pd, v23ab, 23d, 31a, RSC, PCV), together with the left nucleus accumbens, the right auditory-association area TE1m, and left piriform cortex. In the FC layer, heritability was more heterogeneous and reached higher values. The right amygdala was a clear outlier (*a*^2^ = 0.88), followed by right area p32 (0.56), left s32 (0.53), right anterior ventral insula (AVI, 0.49), right premotor eye field (PEF, 0.43) and left area TF (0.43); the FC top-20 additionally included many temporal-lobe regions (parahippocampal PHA1/PHA3, STV, TE1a, STSva, EC, MST) and lateral prefrontal areas (45, FOP4, p9-46v). By subsystem, mean FC *a*^2^ was highest in insular (0.120) and subcortical (0.100) regions and lowest in occipital cortex (0.001); in SC, mean *a*^2^ was similar across association subsystems (*≈*0.04) and again lowest in occipital cortex (0.007).

**Figure 2:**
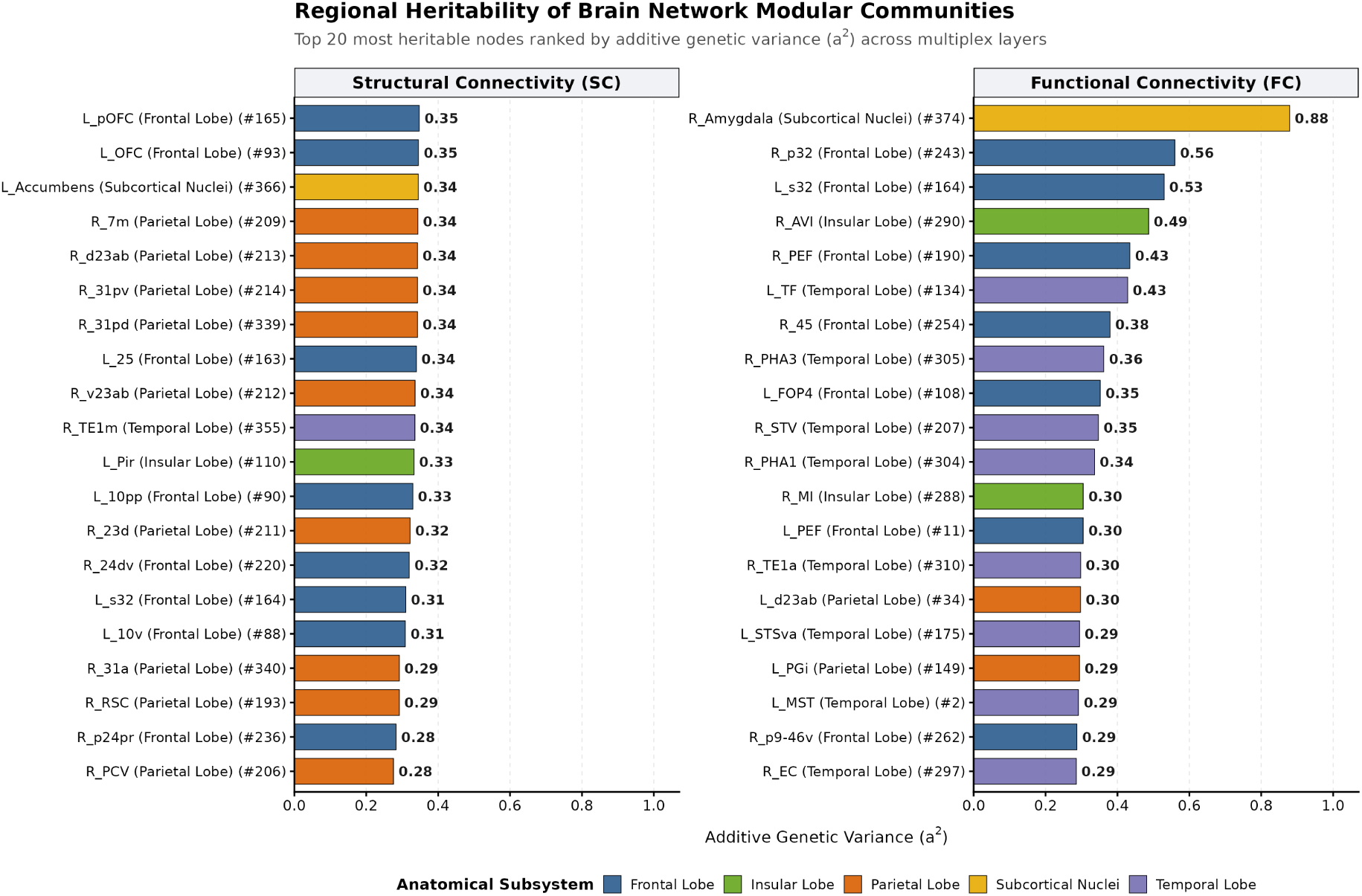
Regional heritability of multiplex modular communities. Top 20 regions ranked by additive genetic variance (*a*^2^) of community co-membership density in the SC layer (left) and FC layer (right). Bars are colored by anatomical subsystem. Region labels give the HCP-MMP1.0 area, subsystem and node index.

Variance decomposition of the top-ranked regions (Figure 3) showed that in SC essentially all non-genetic variance was unique environmental (shared-environment estimates were close to zero, *∼* 10*^−^*^11^, i.e., on the lower parameter bound), yielding an *a*^2^/*e*^2^ split of roughly 0.35/0.65. In FC, the amygdala was the only region for which unique environment explained a minority of variance (0.12); for other top regions, *a*^2^ ranged from 0.30 to 0.56 with the remainder unique environment.

**Figure 3:**
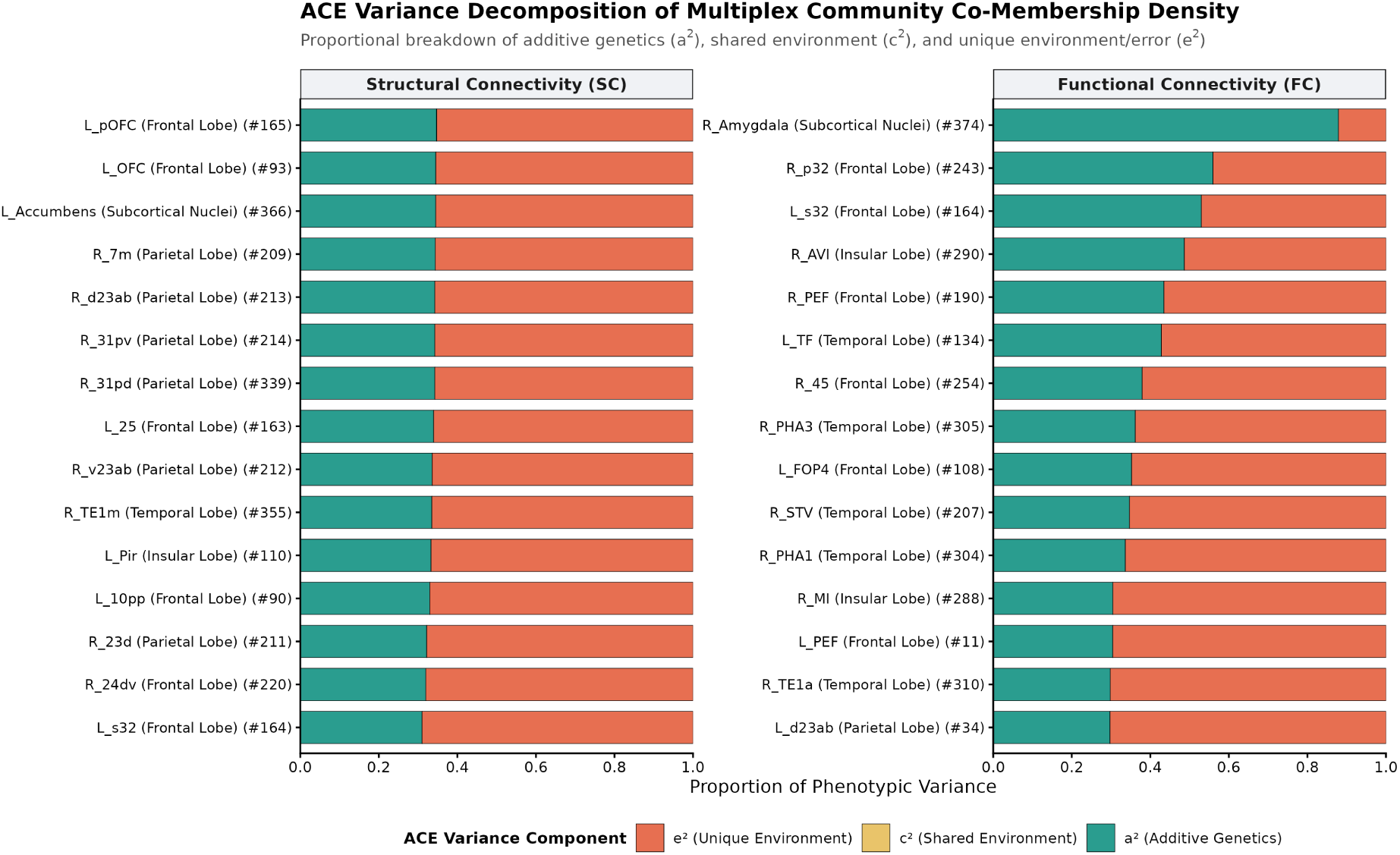
ACE variance decomposition of community co-membership density. Proportional contributions of additive genetic (*a*^2^, green), shared environmental (*c*^2^, yellow) and unique environmental (*e*^2^, red) variance for the 15 most heritable regions in each layer. The *c*^2^ component is estimated at *≈* 0 for all displayed regions.

### 3.4 Heritability maps correlate with distinct transcriptional programs (HCP-377)

Finally, we related regional heritability to gene expression across the 360 regions with AHBA data. Spearman correlations between *a*^2^ and expression of 15,633 genes ranged from *−*0.29 to +0.31 in both layers (95th percentile: 0.177 for FC; 0.149 for SC). The genes most strongly associated with FC heritability included *LRRC3B*, *FABP7*, *PCSK5*, *KCNA5*, and *WNT4* (*ρ ≈* 0.29–0.31), and those most strongly associated with SC heritability included *TINCR*, *NTSR1*, *MBOAT7*, *SLC26A11*, and *SYT10* (*ρ ≈* 0.29–0.31).

Enrichment analysis of the top 5% of genes (Figure 4; Table 3) returned 164 significant terms for SC (103 GO:BP, 58 GO:CC, 2 Reactome, 1 WikiPathways) and 70 for FC (36 GO:BP, 34 GO:CC). The SC set was dominated by two themes: synaptic signaling (chemical synaptic transmission, anterograde trans-synaptic signaling, trans-synaptic signaling; 49 of 508 annotated genes each, *q*_FDR_ = 8.7 *×* 10*^−^*^5^) together with nervous system development (122 of 1,724 genes, *q*_FDR_ = 8.3 *×* 10*^−^*^5^), and a cluster of metal-ion response terms, with cellular response to copper ion the most significant term overall (*q*_FDR_ = 1.3*×*10*^−^*^5^; 9 of 18 genes), followed by cadmium-ion, copper-ion detoxification and metal-ion stress response terms. The FC set was less significant (*q*_FDR_ *≥* 0.0022) and centered on neuronal development: generation of neurons (78 of 1,006 genes, *q*_FDR_ = 0.0022), nervous system development (104 of 1,724, *q*_FDR_ = 0.0061), neurogenesis (*q*_FDR_ = 0.0091) and neuron differentiation (*q*_FDR_ = 0.015), together with cardiac chamber and heart development terms and the GABA receptor complex (6 of 21 genes, *q*_FDR_ = 0.024).

**Figure 4:**
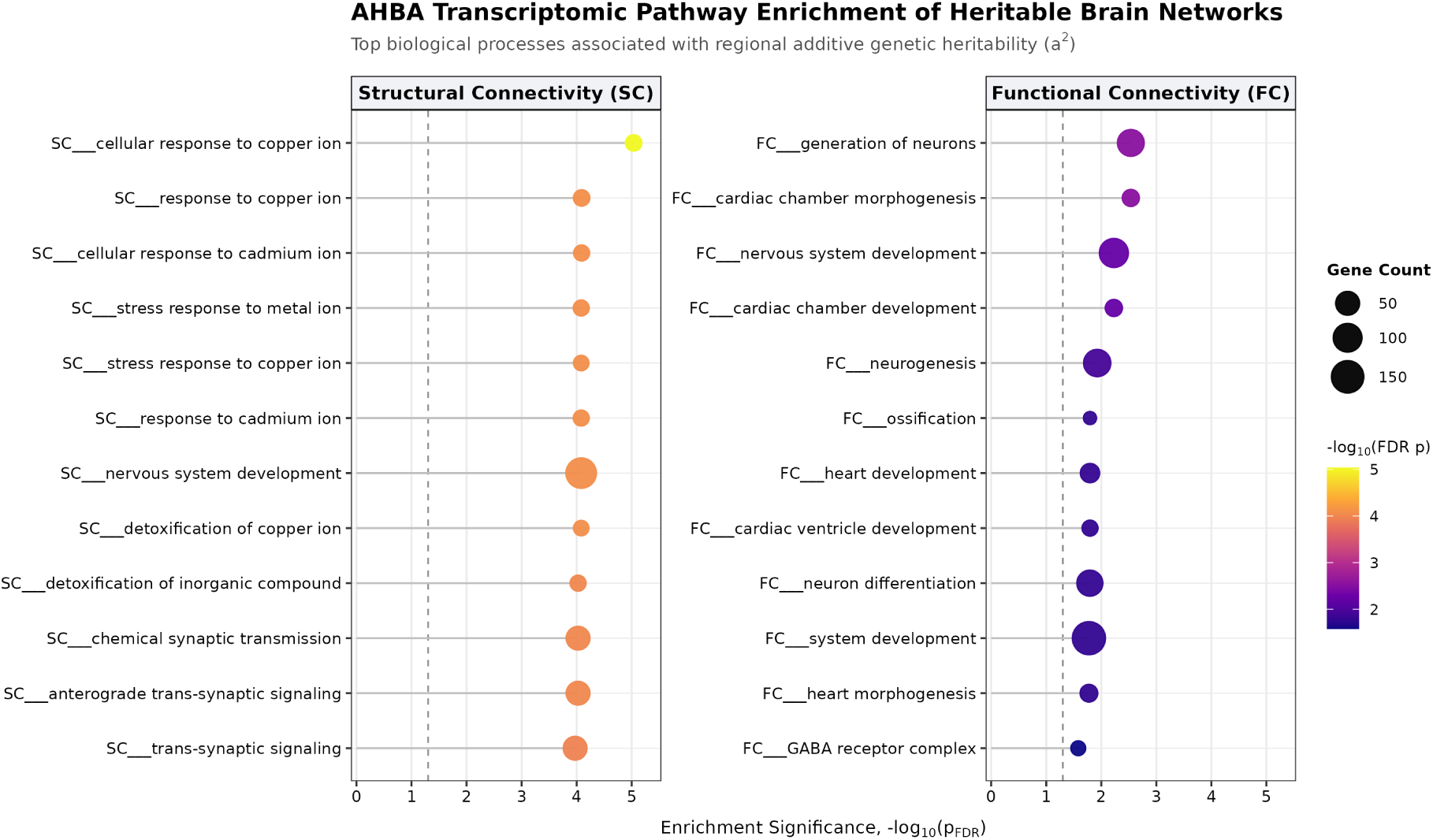
Transcriptomic pathway enrichment of heritable brain networks. Top 12 enriched terms among genes whose regional expression correlates most positively with additive genetic heritability (*a*^2^) of community co-membership density in SC (left) and FC (right). Point size indicates the number of query genes annotated to a term; color and horizontal position indicate *−* log_10_ of the FDR-adjusted *p*-value. The dashed line marks *q*_FDR_ = 0.05.

**Table 3:** Selected enriched terms among genes associated with regional heritability. Query set: top 5% of genes by Spearman correlation with *a*^2^. *k*: query genes annotated to the term; *K*: term size; *q*: FDR-adjusted *p*.

| Layer | Term | Source | *k* | *K* | *q*<sub>FDR</sub> |
|---|---|---|---|---|---|
| SC | Cellular response to copper ion | GO:BP | 9 | 18 | 1.3 × 10<sup>−5</sup> |
| SC | Response to copper ion | GO:BP | 9 | 24 | 8.1 × 10<sup>−5</sup> |
| SC | Cellular response to cadmium ion | GO:BP | 8 | 18 | 8.1 × 10<sup>−5</sup> |
| SC | Nervous system development | GO:BP | 122 | 1724 | 8.3 × 10<sup>−5</sup> |
| SC | Chemical synaptic transmission | GO:BP | 49 | 508 | 9.4 × 10<sup>−5</sup> |
| SC | Trans-synaptic signaling | GO:BP | 49 | 513 | 1.1 × 10<sup>−4</sup> |
| FC | Generation of neurons | GO:BP | 78 | 1006 | 0.0022 |
| FC | Cardiac chamber morphogenesis | GO:BP | 11 | 83 | 0.0022 |
| FC | Nervous system development | GO:BP | 104 | 1724 | 0.0061 |
| FC | Neurogenesis | GO:BP | 83 | 1160 | 0.0091 |
| FC | Neuron differentiation | GO:BP | 70 | 956 | 0.015 |
| FC | GABA receptor complex | GO:CC | 6 | 21 | 0.024 |

### 3.5 Robustness across parcellations (Brainnetome-246)

### Whole-network similarity replicates in direction

Repeating the pair-level analysis in BN-246 gave the same qualitative picture (Figure 5A; Table 4; full statistics in Table S1 and Figure S1). The MZ–DZ difference had the same sign as in HCP-377 in all eight comparisons, and the three effects that survived FDR correction in HCP-377 were also significant after correction in BN-246 with comparable effect sizes: the overlap of the FC edge (MZ advantage 19.9% vs. 20.7% in HCP-377; permutation *p* = 0.017, *q*_FDR_ = 0.046, distance from the SC network (13.4% vs. 14.4%; *p* = 0.012, *q*_FDR_ = 0.046) and loss of SC information (8.1% vs. 15.4%; *p* = 0.014, *q*_FDR_ = 0.046). FC network distance was nominally significant in both atlases (*p* = 0.022 and 0.040; *q* = 0.045 and 0.080), and FC information loss showed the same trend in both (*p* = 0.066 and 0.070). Global nodal strength gave the same conclusion in both atlases: *a*^2^ = 0.16 (SC) and 0 (FC) in BN-246, with the AE model preferred (LRT *p* = 0.13 and 0.38). In sum, the whole-network evidence for greater MZ than DZ similarity is directionally reproducible, and the three metrics that were significant in the primary atlas were also significant after correction in the second.

**Figure 5:**
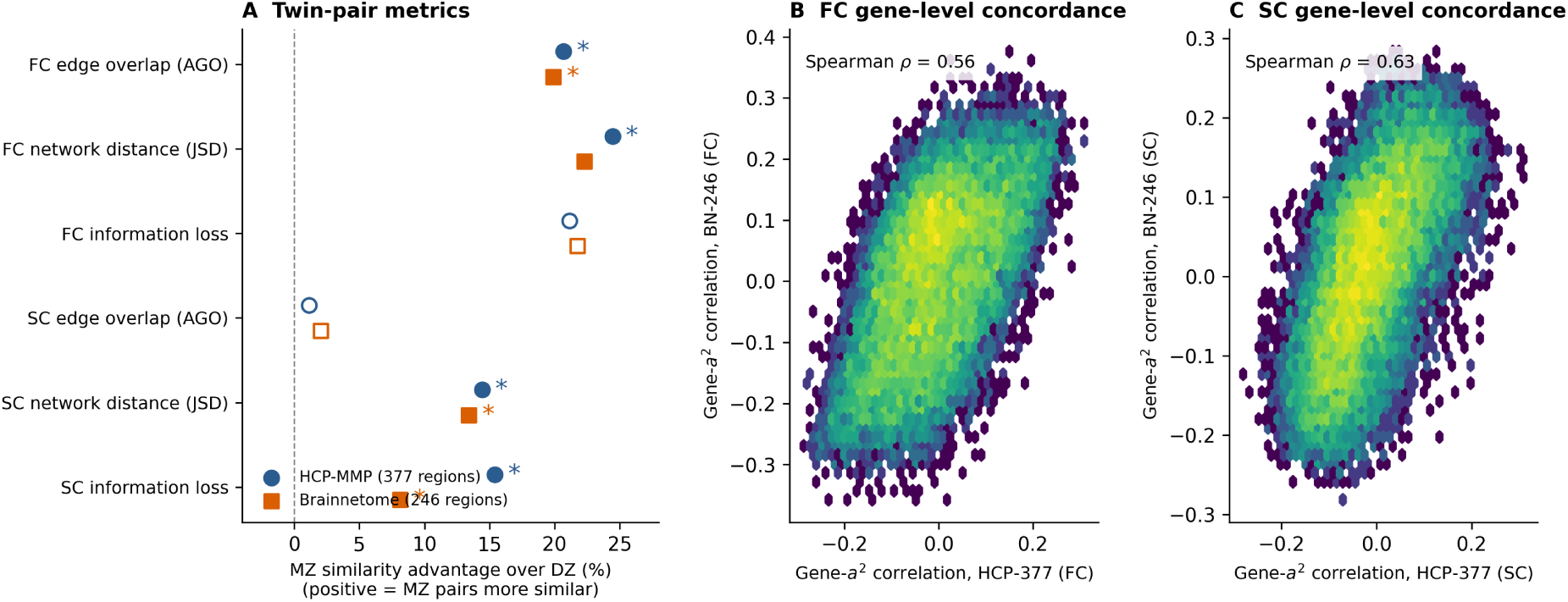
Cross-parcellation robustness. (A) MZ similarity advantage (% difference of MZ from DZ median, positive = MZ pairs more similar) for six twin-pair metrics in HCP-377 (blue circles) and BN-246 (orange squares). Filled symbols: permutation *p <* 0.05 (uncorrected); asterisks: *q*_FDR_ *<* 0.05. (B, C) Density plots of the gene-wise Spearman correlation with regional *a*^2^ in HCP-377 (x-axis) vs. BN-246 (y-axis) for FC (B) and SC (C), for 15,633 genes.

**Table 4:** Cross-parcellation comparison of MZ–DZ effects on twin-pair metrics. MZ advantage: percentage difference of the MZ median from the DZ median, signed so that positive values indicate greater similarity in MZ pairs. *p*: permutation *p*-value; *q*: Benjamini–Hochberg adjusted across the eight tests within each atlas. Bold: *q <* 0.05.

|  |  | HCP-377 (primary) |  |  | BN-246 (robustness) |  |  |
| Modality | Metric | MZ adv. (%) | *p* | *q* | MZ adv. (%) | *p* | *q* |
|---|---|---|---|---|---|---|---|
| FC | AGO | 20.7 | 0.014 | **0.038** | 19.9 | 0.017 | **0.046** |
| FC | JSD | 24.5 | 0.022 | **0.045** | 22.3 | 0.040 | 0.080 |
| FC | Info loss | 21.1 | 0.066 | 0.106 | 21.8 | 0.070 | 0.113 |
| SC | AGO | 1.1 | 0.343 | 0.392 | 2.0 | 0.381 | 0.381 |
| SC | JSD | 14.4 | 0.009 | **0.037** | 13.4 | 0.012 | **0.046** |
| SC | Info loss | 15.4 | 0.009 | **0.037** | 8.1 | 0.014 | **0.046** |

### Regional heritability is only partly reproducible

BN-246 gave the same overall distribution of regional heritability as HCP-377: the median *a*^2^ was zero in both layers, 193 (SC) and 167 (FC) of 246 regions had *a*^2^ *<* 0.01, unique environment accounted on average for 94.7% (SC) and 92.0% (FC) of variance, and the maximum *a*^2^ was 0.30 (SC) and 0.47 (FC). The identity of the most heritable regions agreed only partially (Table 5; Figures S2 and S3). In the FC layer, three findings were reproduced. Right amygdala was among the most heritable regions in both atlases (rank 1 of 377, *a*^2^ = 0.88, in HCP-377; rank 6 of 246, lateral amygdala, *a*^2^ = 0.30, in BN-246). Medial temporal regions (parahippocampal, entorhinal and perirhinal cortex) were consistently among the top-ranked areas (e.g., HCP-377: PHA3 0.36, PHA1 0.34, EC 0.29; BN-246: TH 0.40, area 35/36r 0.36, EC 0.30). The insula was the subsystem with the highest mean FC *a*^2^ in both atlases (0.120 and 0.123), with the right hypergranular insula the top BN-246 region (0.47) and the right anterior ventral insula the fourth in HCP-377 (0.49). In addition, medial prefrontal/cingulate regions were highly ranked in both atlases, but the specific areas differed (subgenual and pregenual areas s32 and p32 in HCP-377, caudal area 23c and orbitofrontal area 11l in BN-246). In contrast, the FC result for occipital cortex, which was the lowest in HCP-377 (mean *a*^2^ = 0.001), was not reproduced (BN-246 mean 0.039, with two inferior occipital regions at *a*^2^ *≈* 0.23–0.24), and the parietal lobe, which had moderate mean *a*^2^ in HCP-377 (0.038), was the lowest in BN-246 (0.002).

**Table 5:** Regional heritability (*a*^2^**) of community co-membership density: convergence across parcellations.** Mean *a*^2^ by lobe (number of regions in parentheses) and the rank of the right amygdala. Full lobe-level statistics are in Table S2.

|  | FC |  | SC |  |
|  | HCP-377 | BN-246 | HCP-377 | BN-246 |
|---|---|---|---|---|
| *Mean a<sup>2</sup> by lobe* |  |  |  |  |
| Insular | 0.120 (16) | 0.123 (12) | 0.039 (16) | 0.033 (12) |
| Temporal | 0.068 (90) | 0.075 (56) | 0.044 (90) | 0.065 (56) |
| Subcortical | 0.100 (19) | 0.034 (36) | 0.022 (19) | 0.034 (36) |
| Frontal | 0.077 (130) | 0.034 (68) | 0.041 (130) | 0.006 (68) |
| Parietal | 0.038 (98) | 0.002 (38) | 0.044 (98) | 0.020 (38) |
| Occipital | 0.001 (24) | 0.039 (22) | 0.007 (24) | 0.000 (22) |
| Limbic | – | 0.052 (14) | – | 0.001 (14) |
| *Rank of right amygdala (of 377 / of 246 regions)* |  |  |  |  |
|  | 1 | 6 | 72 | 3 |

In the SC layer, the regional pattern was not reproduced. The most heritable HCP-377 regions were located in orbitofrontal/ventromedial prefrontal and posteromedial parietal cortex, whereas in BN-246 the top-20 were mainly right temporal, medial temporal and subcortical regions (12 temporal and 5 subcortical regions, including inferior temporal area 20, medial area 38, lateral amygdala, parahippocampal areas, hippocampus, and posterior parietal and occipital thalamus). Only the occipital cortex (lowest in both atlases; mean *a*^2^ = 0.007 and 0.000) and the general prominence of the medial temporal lobe were shared. Another striking feature of BN-246 was hemispheric asymmetry: all top-20 SC regions and 18 of the top-20 FC regions were in the right hemisphere, and all 123 left-hemisphere SC regions had *a*^2^ = 0, whereas HCP-377 showed no such asymmetry (12 right and 8 left regions among the top 20 in both layers). The asymmetry reproduced in an independent rerun of the pipeline and is therefore not a coding artifact; it remains unexplained and requires checking against the left-hemisphere structural matrices before any interpretation.

### Transcriptomic associations

The gene-wise correlations with regional heritability were highly concordant across atlases (Figure 5B,C): Spearman *ρ* = 0.56 for FC and 0.64 for SC across 15,633 genes. The top-5% query sets (782 genes each) shared 230 genes for FC and 134 for SC, 5.9 and 3.4 times the number expected by chance (39; hypergeometric *p <* 10*^−^*^37^ for both). This concordance should be interpreted with care, since both atlases draw on the same six-donor expression dataset and the same twin sample, so a shared spatial expression gradient contributes to the agreement. At the level of enriched terms, FC results were qualitatively similar in the two atlases (Table S3, Figure S4): BN-246 returned 34 significant GO cellular-component terms and no biological-process terms, dominated by the postsynaptic and synaptic membrane (postsynaptic membrane, 5 of 115 genes, *q* = 0.0087; asymmetric glutamatergic excitatory synapse; synaptic membrane; dendrite; *q ≤* 0.04), which is consistent with the neuronal/synaptic (and GABA receptor complex) themes in HCP-377, although the individual terms differ and rest on few genes. The SC results differed: BN-246 returned 839 significant terms (540 GO:BP, 155 GO:CC, 120 Reactome, 18 KEGG, 6 WikiPathways), dominated by immune and microglial processes (leukocyte activation, *q* = 2.4 *×* 10*^−^*^8^, 48 of 734 genes; regulation of immune system process, *q* = 2.4 *×* 10*^−^*^8^, 61 of 1318 genes; TYROBP causal network in microglia, *q* = 3.3 *×* 10*^−^*^8^, 17 of 60 genes; synapse pruning, 6 of 9 genes, *q* = 2.6 *×* 10*^−^*^7^), rather than the synaptic-signaling, nervous-system-development and metal-ion terms found for HCP-377. Although synapse pruning links the two domains biologically, the top-ranked terms did not overlap, and we therefore consider the SC-related enrichment atlas-dependent.

### Which results to rely on

Taken together, the whole-network MZ–DZ effects, the low overall regional heritability, the FC prominence of insular, medial temporal and amygdalar regions, and the gene-level concordance are reproducible across parcellations. The SC regional map, the occipital and parietal FC values, and the SC-related enrichment terms are not, and are treated as exploratory.

## 4 Discussion

Using a multilayer network framework in the HCP twin sample and two independent parcellations, we found that (i) MZ twins have more similar network topology than DZ twins in a modality-dependent manner, and this was directionally reproduced across parcellations, although the FDR-corrected significance was borderline in the second atlas; (ii) genetic influence on the community architecture of the SC–FC multiplex is small for most regions, with a minority of regions showing moderate heritability whose FC pattern (right amygdala, medial temporal and insular cortex) was partly reproducible across parcellations, whereas the SC regional pattern was not; and (iii) the genes whose expression tracks regional heritability were highly concordant across parcellations, but the biological themes they enriched were consistent for FC and not for SC.

### 4.1 Twin similarity of multiplex topology

The pair-level analysis provides evidence that global network organization is more concordant in MZ than in DZ twins. This result is in line with earlier reports of heritable structural and functional network properties [7–10], but differs from those studies in that it uses multilayer, information-theoretic measures that compare the entire network of one twin with that of the co-twin, rather than univariate graph metrics. The result is not specific to one parcellation: all eight informative metrics showed the same direction of MZ–DZ difference in HCP-377 and BN-246 with similar magnitudes (Figure 5A), even though the atlases differ in the number, size and definition of regions. This agreement is more informative than the significance status of any single test, since the three effects that survived correction in the primary atlas also survived in the second (*q* = 0.046). Because both analyses use the same participants, they cannot be pooled as independent replications, and we therefore describe the evidence as consistent rather than confirmed.

The dissociation between modalities is noteworthy: in SC, MZ twins were distinguished by their spectral distance and reducibility rather than by the raw fraction of shared edges, whereas in FC edge overlap and spectral distance both separated the zygosity groups. One interpretation is that the spectral measures capture the global organization of the SC network (e.g., its hub and modular architecture), which may be preserved across co-twins even when the exact identity of individual thresholded streamlines is not, while FC edges—derived from time series with more between-session variability—are informative about exact similarity only when averaged across the network. We consider this reading speculative: our design cannot separate genetic effects from measurement reliability, which differs between modalities, and the individual effects are modest.

We did not find evidence for a heritable component of global nodal strength in either atlas. With 83 pairs, ACE models have low power to distinguish *a*^2^ from *c*^2^, and the SC estimates (with the largest point estimate for *c*^2^) should be interpreted with caution. The pair-level results suggest that the topology of the networks, rather than their overall connection strength, carries the genetic signal, in keeping with the fact that we matched network density across individuals.

### 4.2 Regional genetic influence on multiplex communities depends on the parcellation

The regional analysis indicates that genetic influence on the community affiliation of most regions is small and that variation in these phenotypes is dominated by unique environmental influences and noise. This is not surprising for a phenotype derived from a stochastic community-detection algorithm applied to individual, thresholded networks, and it was the case in both atlases (median *a*^2^ = 0; unique environment 89%–95% of variance on average). What stands out is the tail of the distribution, but the identity of the regions in the tail is only partly stable.

In FC, three features were common to both atlases: the prominence of the right amygdala, of medial temporal regions (parahippocampal, entorhinal and perirhinal cortex), and of the insula. These limbic and paralimbic regions have a protracted cytoarchitectural and connectional heterogeneity, and are among the regions whose functional connectivity is most influenced by interoceptive and affective processes; they are also consistent with reports that the connectivity of hub-like and transmodal regions is under stronger genetic control than that of unimodal regions [11]. The magnitude of the amygdala effect was, however, atlas-dependent (*a*^2^ = 0.88 in HCP-377, where the amygdala is a single parcel, vs. 0.30 in BN-246, where it is split in medial and lateral nuclei parcels), which illustrates that regional heritability estimates of a coarse phenotype depend on the parcel definition. The FC results for medial prefrontal/cingulate areas were similar in kind (subgenual/pregenual in HCP-377; caudal cingulate and orbitofrontal in BN-246) but not in exact location, and the occipital and parietal FC findings were not reproduced.

In SC, the HCP-377 finding of high heritability in orbitofrontal/ventromedial prefrontal and posteromedial parietal cortex (regions that anchor default-mode and limbic networks) was not reproduced: the top SC regions in BN-246 were right temporal, medial temporal and subcortical. We can only speculate why. The most heritable SC regions in each atlas form a plateau of regions with near-identical *a*^2^ (about 0.34 in HCP-377), which is characteristic of a phenotype, module-size, that is shared by all regions in a module; small changes in which regions are assigned to a module can therefore re-order these plateaus. In addition, the two parcellations divide the cortex and subcortex differently (e.g., 36 vs. 17–19 subcortical parcels), and the SC layers of BN-246 showed a pronounced right-hemispheric predominance with *a*^2^ = 0 in every left-hemisphere region, an asymmetry that was absent in HCP-377 and that we cannot at present explain biologically. We therefore do not interpret the SC regional map, and we consider the regional findings as a source of hypotheses for parcellation-independent (e.g., vertex-wise or multi-resolution) analyses in larger samples.

### 4.3 Transcriptomic correlates

Genes whose expression tracks regional heritability were, to a large extent, the same in both atlases (Spearman *ρ* = 0.56 for FC and 0.64 for SC across genes), which shows that the association between expression and heritability is not an idiosyncrasy of one parcellation. It does not, by itself, show that the two heritability maps agree, or that the associations are specific to heritability: both atlases sample the same six-donor expression dataset, and spatial gradients in expression (for example, along the sensory–association axis) would produce correlated gene rankings for any smooth regional map.

The FC-related gene sets converged on neuronal and synaptic themes in both parcellations (neurogenesis, neuronal differentiation and GABA receptor complex in HCP-377; postsynaptic and glutamatergic synapse terms in BN-246). This is biologically plausible, since functional coupling depends on the excitation–inhibition balance [14], but all of these enrichments were modest and based on a small number of genes and should be considered hypothesis-generating. The SC-related enrichment was not stable across atlases: synaptic-signaling, nervous-system-development and metal-ion terms in HCP-377, immune/microglial terms (including synapse pruning) in BN-246. The copper/cadmium-ion terms in HCP-377 are small (14–24 genes) and overlap heavily (7–9 genes each), which suggests that they reflect a single small gene cluster (possibly metallothioneins) rather than independent signals. Similarly, the very small *q*-values of immune terms in BN-246 reflect a large number of overlapping terms rather than independent evidence. The cardiac terms in the HCP-377 FC list most likely reflect pleiotropic developmental regulators shared between heart and nervous-system development. Given the discordance, we do not draw mechanistic conclusions from SC-related enrichment terms.

### 4.4 Limitations

Several limitations should be borne in mind.

#### Sample size and statistical power

With 56 MZ and 27 DZ pairs, the pair-level effects are modest and rest on *q*-values that are just below (HCP-377) or just above (BN-246) 0.05, and the confidence intervals of ACE components are wide. Replication in larger cohorts (e.g., the complete HCP twin sample or other twin registries) is needed. In addition, the classical twin design assumes equal environments and no assortative mating, and its estimates refer to this specific population of young adults.

#### Parcellation dependence

Repeating the analysis in a second parcellation was informative precisely because it showed that some results are stable and others are not. However, two atlases are not enough to decide which regional results are parcellation-invariant, and the analyses on the two atlases are not statistically independent because they use the same individuals, the same tractography and time series and the same expression dataset. Regions in different atlases cannot be matched one-to-one, so regional comparisons were qualitative or at the level of lobes. Analyses at a common resolution (e.g., vertex-wise or multi-resolution parcellations) would be a more direct test.

#### Node-level inference

The likelihood-ratio tests comparing ACE and AE models did not return valid *p*-values for the nodal models (in either atlas), so no regional *a*^2^ estimate could be tested against zero or corrected for the 754 (HCP-377) and 492 (BN-246) models fitted. The regional results are therefore descriptive rankings. Many nodes have *a*^2^ at the lower bound of zero, and the *a*^2^ distribution is zero-inflated. Neighboring regions that fall into the same module have identical co-membership densities, which is why heritability estimates in the SC layer form plateaus (e.g., *≈*0.34 in HCP-377); the regional estimates are therefore not independent. The very high value for right amygdala in HCP-377 (*a*^2^ = 0.88) is an outlier derived from a single region and phenotype and was not matched in magnitude in BN-246. The majority of SC regions (roughly two-thirds in both atlases) were pinned at the lower bound of the ACE model (*a*^2^ *≈* 10*^−^*^8^), and the reported means therefore include these boundary-hitting regions. The regional estimates are best read as a ranking of the regions in which the model returned non-zero estimates, not as absolute heritabilities.

#### Phenotype definition

Co-membership density is a coarse phenotype: it reflects the size of the module to which a region belongs, and not which regions it is grouped with. A single Louvain partition per individual is also stochastic and dependent on the resolution parameter and on the inter-layer coupling *ω*; consensus partitions, multiple values of *ω* and of the resolution parameter, and alternative multilayer community-detection methods [34, 41] would help to establish robustness, and may account for part of the parcellation dependence. The SC and FC layers were combined without layer-specific weight normalization, so layers with higher weight scale may dominate the modularity optimization. Finally, matched density thresholding at 10% is a standard but arbitrary choice.

### Imaging measures

Both the SC and FC phenotypes are affected by measurement error, which counts toward the unique environment (*e*^2^) component. FC was estimated from a single resting-state session, and Gaussian MI is a monotone function of squared correlation and thus captures linear dependence only.

#### Transcriptomic analysis

The AHBA is based on six donors, with sparse right-hemisphere sampling, and its expression is not from the twin participants. Correlations between two spatial maps are inflated by spatial autocorrelation, and no spatial null model (e.g., spin or variogram-matched permutations) was used, so correlation coefficients (max *|ρ| ≈* 0.31 in HCP-377 and 0.38 in BN-246) should be interpreted as modest and not as evidence for individual genes. In addition, the enrichment analysis used g:Profiler’s default annotated-genome background rather than the set of genes expressed in the brain; this tends to favor brain-related terms and could inflate the enrichment of nervous-system terms. Enrichment analyses restricted to the 15,633 expressed genes as background, combined with spatial null models, should be used to confirm the findings. The enrichment counts and specific *q*-values were regenerated from the current pipeline output; the SC enrichment was less stable across atlases than the FC enrichment, and the immune/microglial theme in BN-246 SC should be treated as atlas-dependent.

### 4.5 Conclusions

Multiplex brain network topology is measurably more similar in MZ than in DZ twins, indicating a genetic contribution, and this was directionally reproduced in two different parcellations; the contribution is modest and depends on modality. Genetic influence on the community affiliation of individual regions is small for most regions, and the regions with the highest heritability in FC (right amygdala, medial temporal and insular cortex) were partly consistent across parcellations, whereas the SC regional profile and its associated enrichment terms were atlas-dependent. Genes correlated with regional heritability were concordant across atlases, with neuronal/synaptic themes for FC. These findings support a genetic contribution to whole-network multiplex topology and generate specific, testable hypotheses about regional and transcriptomic correlates, which need parcellation-independent replication in larger twin samples.

## Data and code availability

The analysis code used in this study is publicly available at https://github.com/dipanjan-neuroscience/MultiplexTwinStudy/tree/main. The Human Connectome Project young-adult data are available from the Connectome Coordination Facility (https://www.humanconnectome.org) and the 2025 BALSA release (https://balsa.wustl.edu/project?project=HCP_YA). Open Access data are available to all registered investigators under the HCP Open Access Data Use Terms. The Restricted Data elements used in this study (twin status, exact age and handedness) require a separate application and individual approval under the HCP Restricted Data Use Terms, and cannot be redistributed; derived variables that depend on these elements (e.g., the zygosity labels used in the twin-pair analyses) are therefore not included in the public repository. AHBA expression data are publicly available at (https://human.brain-map.org).

## Acknowledgments

Data were provided by the Human Connectome Project, WU-Minn Consortium (Principal Investigators: David Van Essen and Kamil Ugurbil; 1U54MH091657) funded by the 16 NIH Institutes and Centers that support the NIH Blueprint for Neuroscience Research, and by the McDonnell Center for Systems Neuroscience at Washington University. SSS was supported by The Axis Bank–Ashoka Postdoctoral Fellowship scheme that provides the essential lifeline for sustaining early-career research in India. SSS’s and DR’s research was made possible through the financial support provided by Research and Development Office (RDO) at Ashoka University.

## Author contributions

SSS (Soibam Shyamchand Singh): Conceptualization, Methodology, Software, Formal analysis, Writing. DG (Debika Ghosh): Software, Formal analysis, Editing. PJ (Pratika Jain): Help in analysis. AB (Arpan Banerjee): Review and editing. NCS (Nandini Chatterjee Singh): Resources, Review and editing. DR (Dipanjan Ray): Conceptualization, Methodology, Writing, Formal analysis, Supervision, Funding acquisition, Review and editing.

## Competing interests

The authors declare no competing interest.

## Supplementary Information: Brainnetome-246 (BN-246) replication

All analyses in this section use the Brainnetome atlas (246 regions) and the same 83 twin pairs (56 MZ, 27 DZ), pipeline and models as the primary HCP-377 analysis.

**Table S1:** BN-246: MZ vs. DZ differences in twin-pair multiplex metrics. Covariate-adjusted medians with bootstrap 95% CIs; *F* from nested ANCOVA; *p*_perm_ from 5000 permutations; *q*_perm_ Benjamini–Hochberg adjusted across eight tests. Bold: *q <* 0.05.

| Modality | Metric | MZ median [95% CI] | DZ median [95% CI] | *F* | *p*<sub>perm</sub> | *q*<sub>perm</sub> |
|---|---|---|---|---|---|---|
| FC | AGO | 0.473 [0.431, 0.512] | 0.394 [0.329, 0.475] | 6.12 | 0.017 | **0.046** |
| FC | JSD | 0.0747 [0.069, 0.086] | 0.0961 [0.087, 0.128] | 4.48 | 0.040 | 0.080 |
| FC | Info loss (%) | 1.332 [1.165, 1.575] | 1.702 [1.585, 1.961] | 3.51 | 0.070 | 0.113 |
| FC | Multi-cluster | 0.136 [0.131, 0.149] | 0.129 [0.114, 0.140] | 1.38 | 0.241 | 0.275 |
| SC | AGO | 0.757 [0.749, 0.771] | 0.742 [0.737, 0.772] | 0.80 | 0.381 | 0.381 |
| SC | JSD | 0.0087 [0.008, 0.010] | 0.0101 [0.009, 0.011] | 6.30 | 0.012 | **0.046** |
| SC | Info loss (%) | 0.164 [0.156, 0.185] | 0.178 [0.168, 0.201] | 6.18 | 0.014 | **0.046** |
| SC | Multi-cluster | 0.0686 [0.064, 0.071] | 0.0680 [0.065, 0.072] | 2.10 | 0.153 | 0.204 |

**Figure S1:**
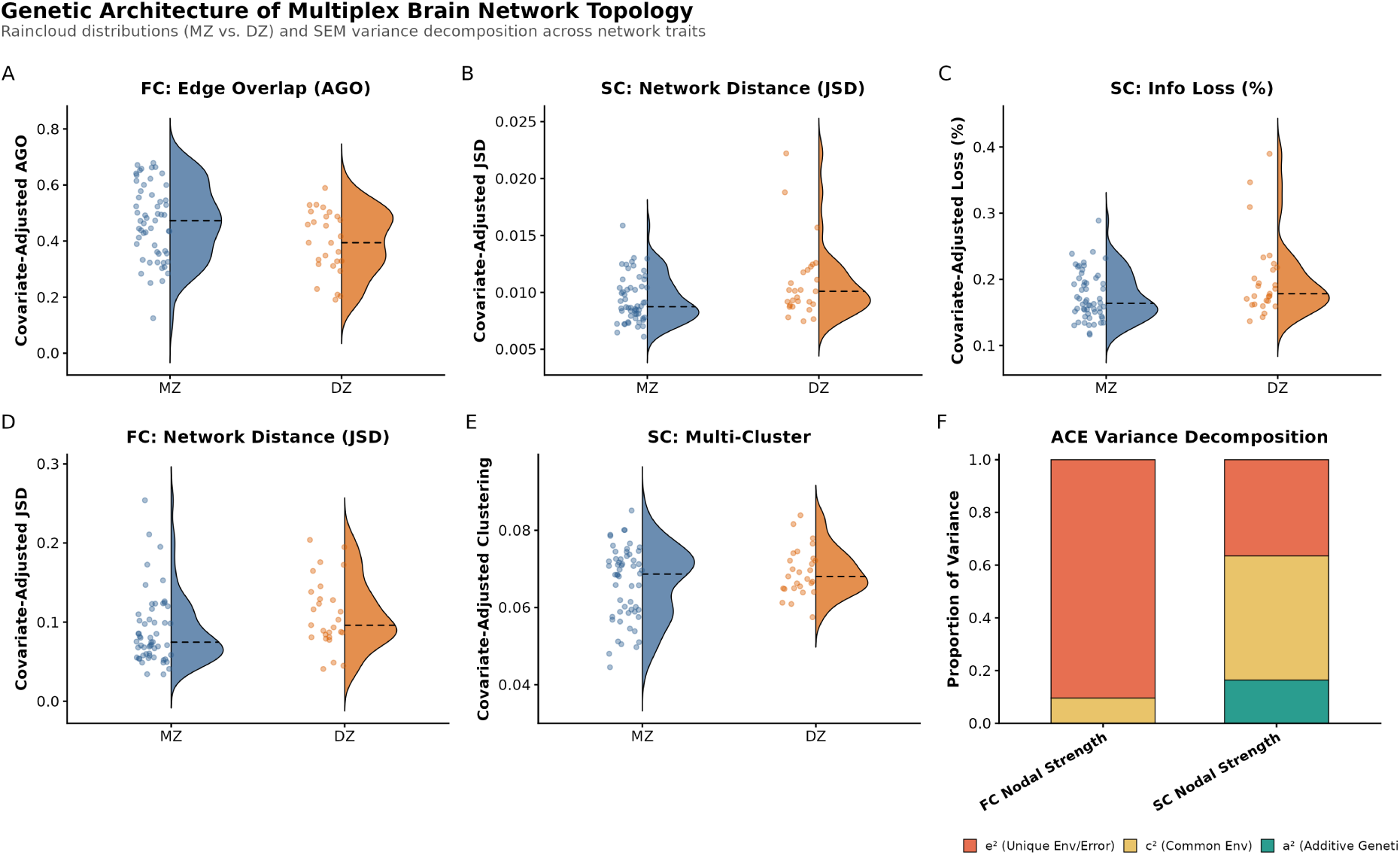
BN-246: genetic architecture of multiplex brain network topology. Same layout as Figure 1 in the main text. (A–E) Covariate-adjusted twin-pair similarity metrics for MZ (blue) and DZ (orange) pairs: (A) FC AGO; (B) SC JSD; (C) SC information loss; (D) FC JSD; (E) SC multilayer clustering. (F) ACE decomposition of mean nodal strength: SC *a*^2^ = 0.16, *c*^2^ = 0.47, *e*^2^= 0.37; FC *a*^2^ = 0, *c*^2^= 0.10, *e*^2^ = 0.90 (AE preferred in both; LRT *p* = 0.13 and 0.38).

**Figure S2:**
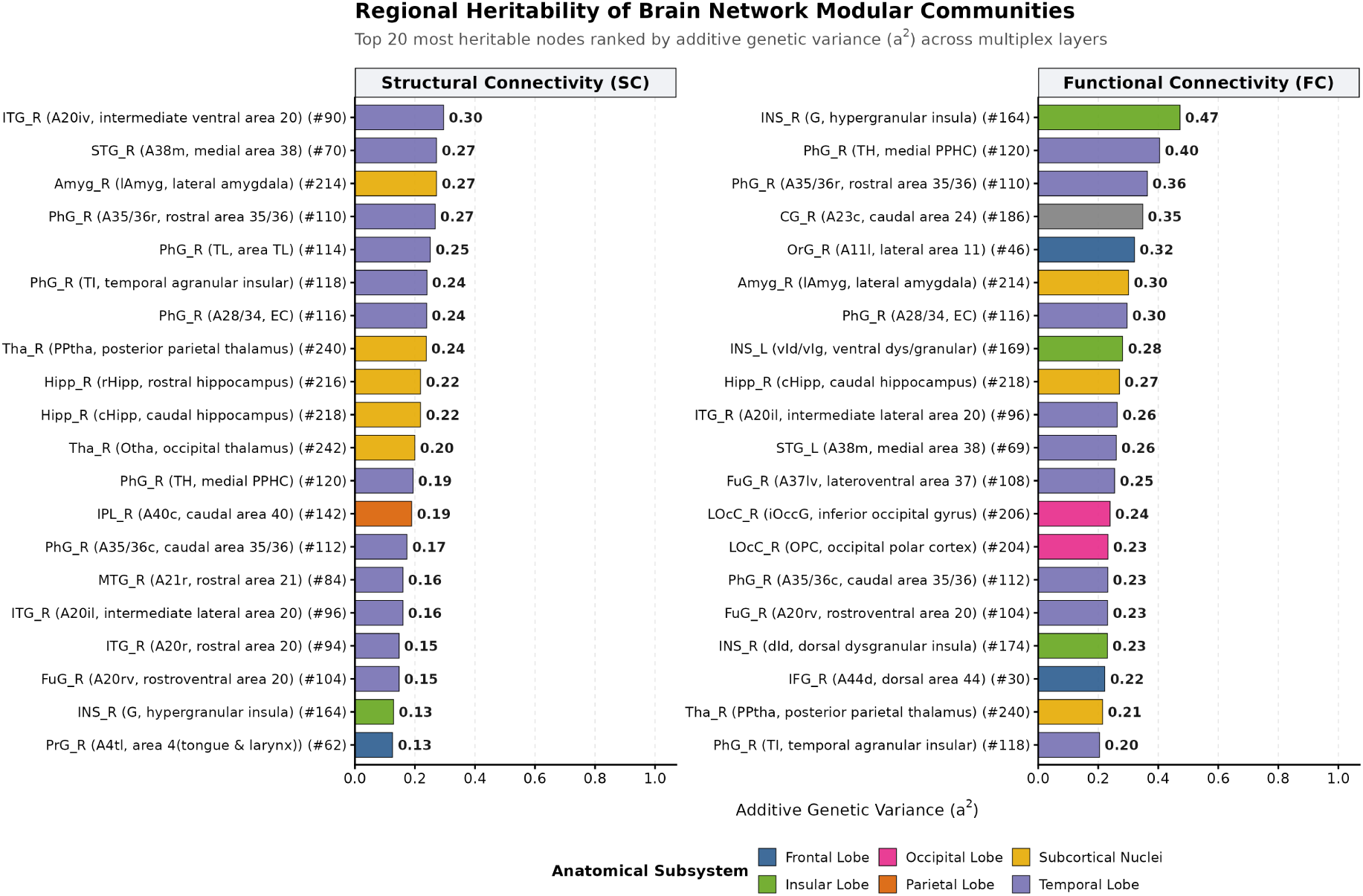
BN-246: regional heritability of multiplex modular communities. Top 20 regions ranked by *a*^2^ of community co-membership density in SC (left) and FC (right), coloured by anatomical subsystem. All top-20 SC regions and 18 of the top-20 FC regions are in the right hemisphere; all 123 left-hemisphere SC regions have *a*^2^ = 0 (see main text).

**Figure S3:**
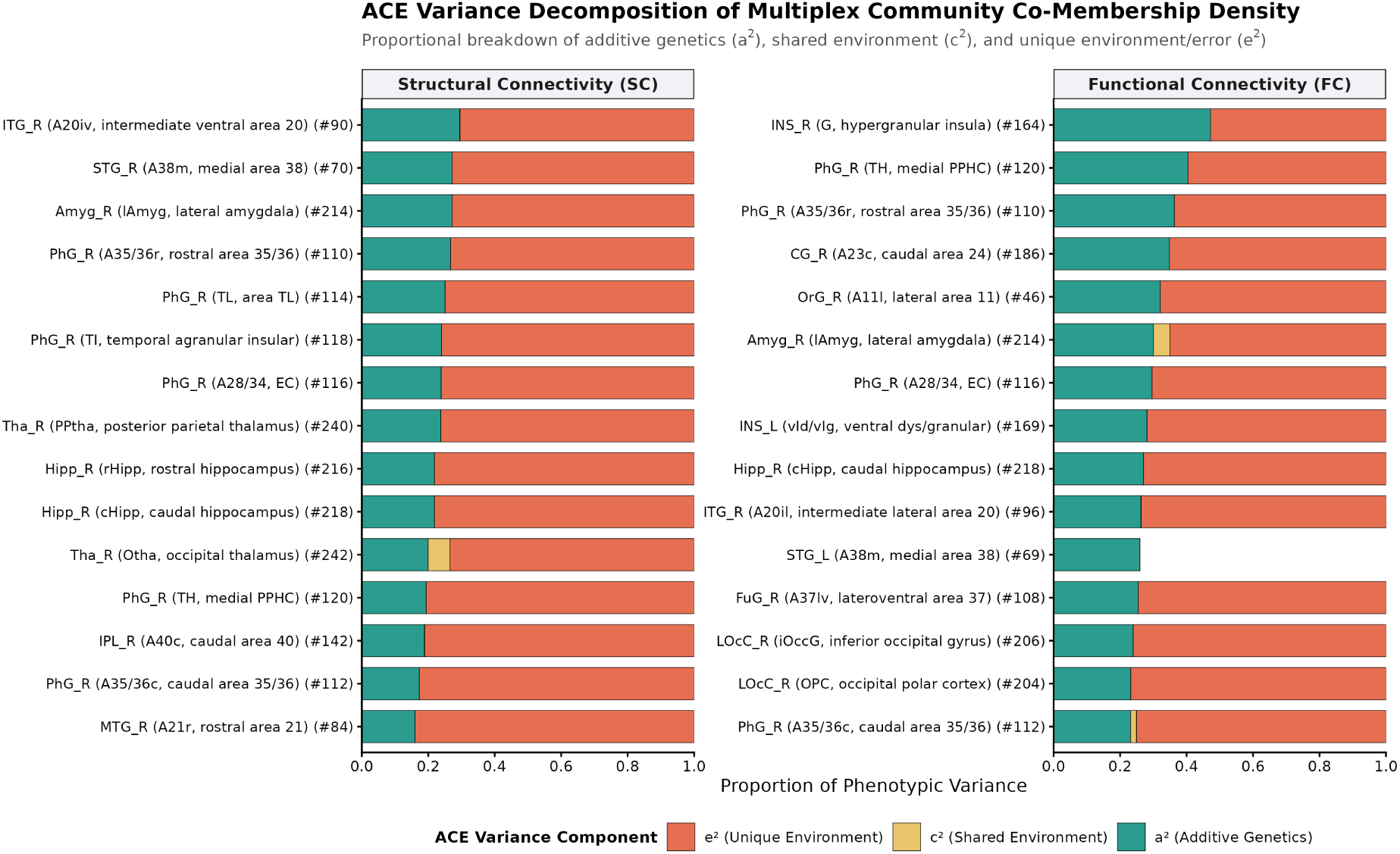
BN-246: ACE decomposition of community co-membership density for the 15 most heritable regions in each layer (*a*^2^ green, *c*^2^ yellow, *e*^2^ red). Shared-environment estimates are at the lower bound for most regions.

**Table S2:**
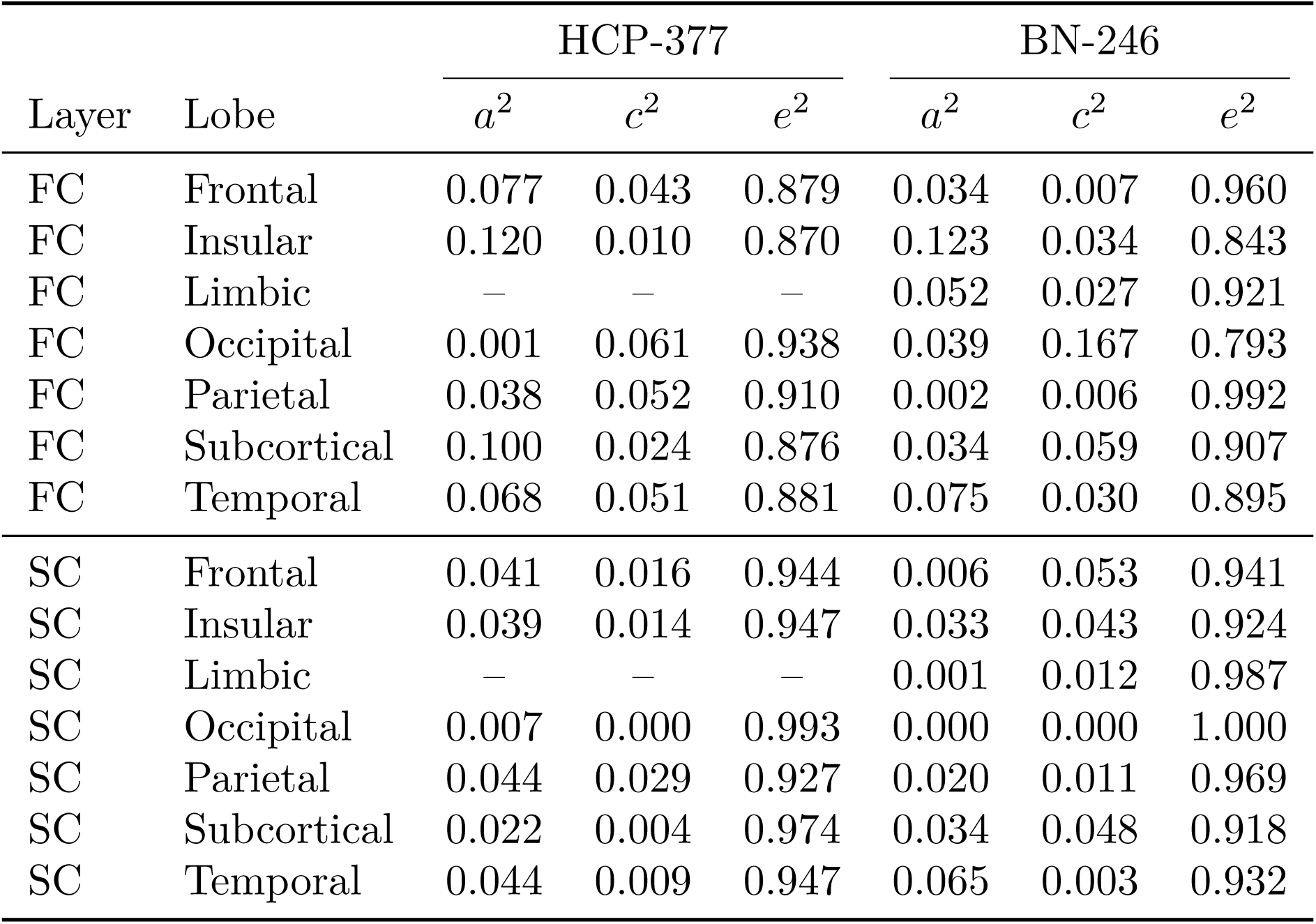
Mean ACE components of co-membership density by lobe in each parcellation. Number of regions in parentheses. Lobe definitions follow each atlas’s own labelling (BN-246 has a separate limbic lobe).

**Table S3:** Descriptive twin-pair dissimilarity of community co-membership vectors (mean across regions; normalized variation of information and Jaccard distance; lower = more similar). Not formally tested. Note that in BN-246 SC, MZ pairs were not more similar than DZ pairs on these descriptive measures, in contrast to HCP-377.

|  |  | HCP-377 |  | BN-246 |  |
| Layer | Measure | MZ | DZ | MZ | DZ |
|---|---|---|---|---|---|
| SC | VI | 0.680 | 0.711 | 0.641 | 0.613 |
| SC | Jaccard | 0.462 | 0.491 | 0.382 | 0.356 |
| FC | VI | 0.907 | 0.923 | 0.845 | 0.880 |
| FC | Jaccard | 0.649 | 0.654 | 0.563 | 0.599 |

**Table S4:**
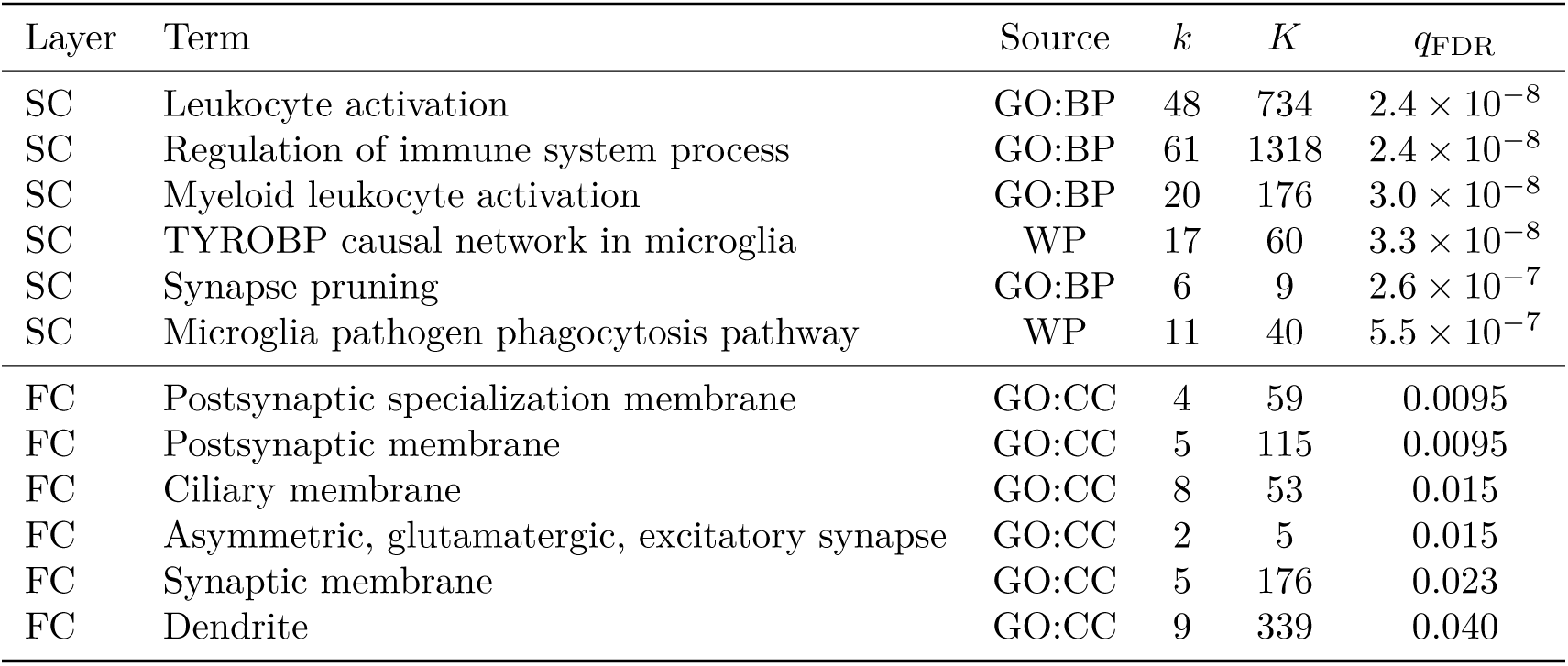
BN-246: top enriched terms among genes associated with regional heritability. Query set: top 5% of genes by Spearman correlation with *a*^2^. *k*: query genes annotated to the term; *K*: term size; *q*: FDR-adjusted *p*. BN-246 returned 839 significant terms for SC (540 GO:BP, 155 GO:CC, 120 Reactome, 18 KEGG, 6 WikiPathways) and 34 for FC (all GO:CC).

| Layer | Term | Source | *k* | *K* | *q*<sub>FDR</sub> |
|---|---|---|---|---|---|
| SC | Leukocyte activation | GO:BP | 48 | 734 | 2.4 × 10<sup>−8</sup> |
| SC | Regulation of immune system process | GO:BP | 61 | 1318 | 2.4 × 10<sup>−8</sup> |
| SC | Myeloid leukocyte activation | GO:BP | 20 | 176 | 3.0 × 10<sup>−8</sup> |
| SC | TYROBP causal network in microglia | WP | 17 | 60 | 3.3 × 10<sup>−8</sup> |
| SC | Synapse pruning | GO:BP | 6 | 9 | 2.6 × 10<sup>−7</sup> |
| SC | Microglia pathogen phagocytosis pathway | WP | 11 | 40 | 5.5 × 10<sup>−7</sup> |
| FC | Postsynaptic specialization membrane | GO:CC | 4 | 59 | 0.0095 |
| FC | Postsynaptic membrane | GO:CC | 5 | 115 | 0.0095 |
| FC | Ciliary membrane | GO:CC | 8 | 53 | 0.015 |
| FC | Asymmetric, glutamatergic, excitatory synapse | GO:CC | 2 | 5 | 0.015 |
| FC | Synaptic membrane | GO:CC | 5 | 176 | 0.023 |
| FC | Dendrite | GO:CC | 9 | 339 | 0.040 |

**Figure S4:**
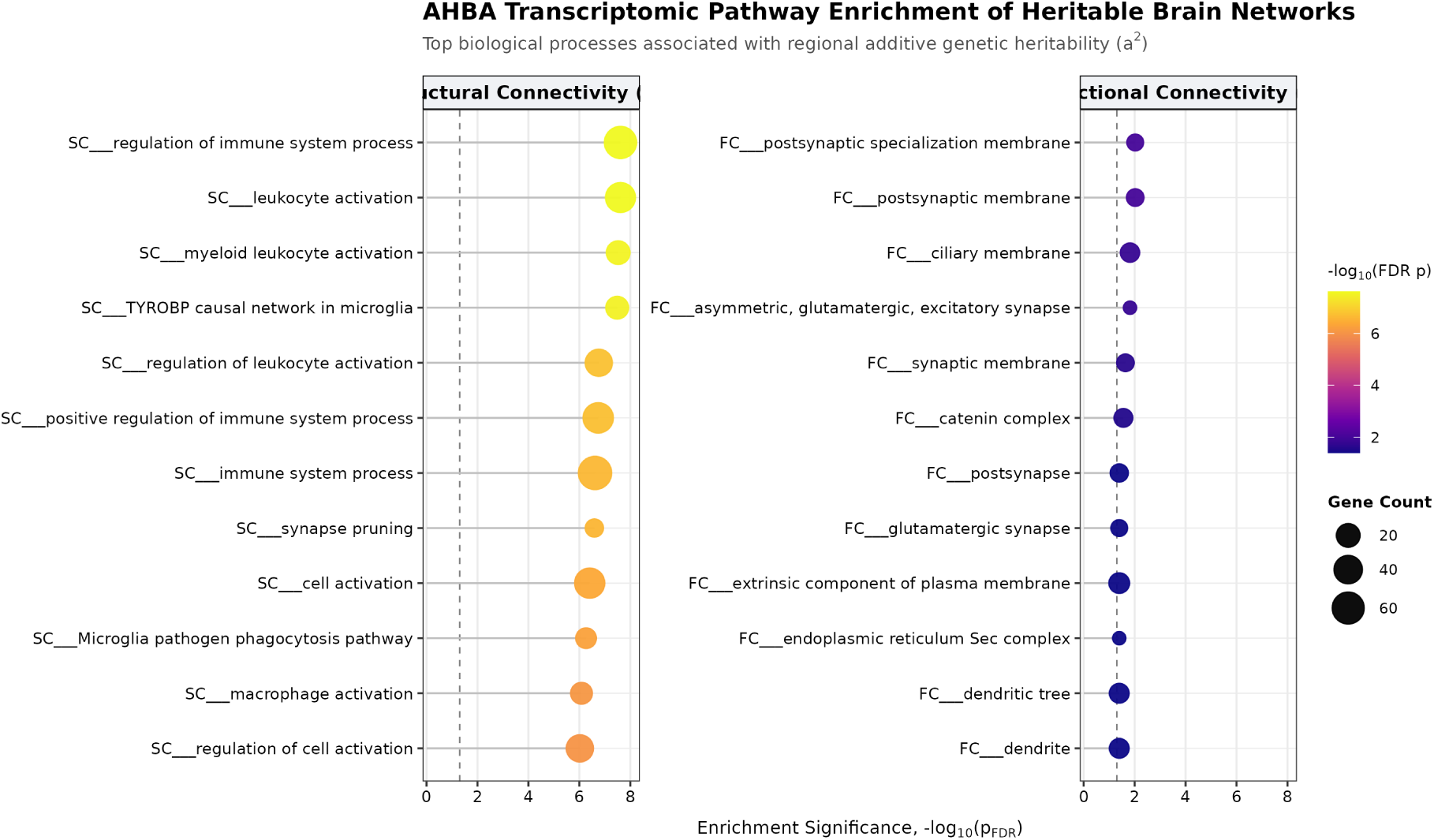
BN-246: transcriptomic pathway enrichment. Top 12 enriched terms among genes whose expression correlates most positively with regional *a*^2^ in SC (left) and FC (right). Point size: number of query genes; colour and position: *−* log_10_ FDR-adjusted *p*; dashed line: *q* = 0.05.

## Notes

https://github.com/dipanjan-neuroscience/MultiplexTwinStudy/tree/main.

https://balsa.wustl.edu/project?project=HCP_YA

### Competing Interest Statement

The authors have declared no competing interest.

## References

[1] Sporns O. Structure and function of complex brain networks. Dialogues in Clinical Neuroscience. 2013;15:247–262.

[2] Rubinov M, Sporns O. Complex network measures of brain connectivity: uses and interpretations. NeuroImage. 2010;52:1059–1069.

[3] Ribeiro FL, dos Santos FRC, Sato JR, Lopez Pinaya W, Biazoli CE. Inferring the heritability of large-scale functional networks with a multivariate ACE modeling approach. Network Neuroscience. 2021;5(2):527–548.

[4] Pourmotabbed H, Clarke DF, Chang C, Babajani-Feremi A. Genetic fingerprinting with heritable phenotypes of the resting-state brain network topology. Communications Biology. 2024;7:1221.

[5] Kivelä M, Arenas A, Barthelemy M, Gleeson JP, Moreno Y, Porter MA. Multilayer networks. Journal of Complex Networks. 2014;2(3):203–271.

[6] De Domenico M. Multilayer modeling and analysis of human brain networks. GigaScience. 2017;6(5):gix004.

[7] Bohlken MM, Mandl RCW, Brouwer RM, et al. Heritability of structural brain network topology: a DTI study of 156 twins. Human Brain Mapping. 2014;35:5295–5305.

[8] Fornito A, Zalesky A, Bassett DS, et al. Genetic influences on cost-efficient organization of human cortical functional networks. Journal of Neuroscience. 2011;31:3261–3270.

[9] Sinclair B, Hansell NK, Blokland GAM, et al. Heritability of the network architecture of intrinsic brain functional connectivity. NeuroImage. 2015;121:243–252.

[10] Colclough GL, Smith SM, Nichols TE, et al. The heritability of multi-modal connectivity in human brain activity. eLife. 2017;6:e20178.

[11] Arnatkeviciute A, Fulcher BD, Oldham S, et al. Genetic influences on hub connectivity of the human connectome. Nature Communications. 2021;12:4237.

[12] Sporns O, Betzel RF. Modular brain networks. Annual Review of Psychology. 2016;67:613–640.

[13] Hawrylycz MJ, Lein ES, Guillozet-Bongaarts AL, et al. An anatomically comprehensive atlas of the adult human brain transcriptome. Nature. 2012;489:391–399.

[14] Richiardi J, Altmann A, Milazzo AC, et al. Correlated gene expression supports synchronous activity in brain networks. Science. 2015;348:1241–1244.

[15] Fulcher BD, Fornito A. A transcriptional signature of hub connectivity in the mouse connectome. Proceedings of the National Academy of Sciences. 2016;113:1435–1440.

[16] Burt JB, Demirtas M, Eckner WJ, et al. Hierarchy of transcriptomic specialization across human cortex captured by structural neuroimaging topography. Nature Neuroscience. 2018;21:1251–1259.

[17] Arnatkeviciute A, Fulcher BD, Fornito A. A practical guide to linking brain-wide gene expression and neuroimaging data. NeuroImage. 2019;189:353–367.

[18] Burt JB, Helmer M, Shinn M, et al. Generative modeling of brain maps with spatial autocorrelation. NeuroImage. 2020;220:117038.

[19] Van Essen DC, Smith SM, Barch DM, et al. The WU-Minn Human Connectome Project: an overview. NeuroImage. 2013;80:62–79.

[20] Tournier JD, Smith R, Raffelt D, et al. MRtrix3: A fast, flexible and open software framework for medical image processing and visualisation. NeuroImage. 2019;202:116137.

[21] Smith RE, Tournier JD, Calamante F, Connelly A. SIFT2: Enabling dense quantitative assessment of brain white matter connectivity using streamlines tractography. NeuroImage. 2015;119:338–351.

[22] Smith SM, Beckmann CF, Andersson J, et al. Resting-state fMRI in the Human Connectome Project. NeuroImage. 2013;80:144–168.

[23] Glasser MF, Coalson TS, Robinson EC, et al. A multi-modal parcellation of human cerebral cortex. Nature. 2016;536:171–178.

[24] Fan L, Li H, Zhuo J, Zhuo J, et al. The human Brainnetome atlas: a new brain atlas based on connectional architecture. Cerebral Cortex. 2016;26:3508–3526.

[25] De Domenico M, Porter MA, Arenas A. MuxViz: a tool for multilayer analysis and visualization of networks. Journal of Complex Networks. 2015;3:159–176.

[26] De Domenico M, Biamonte J. Spectral entropies as information-theoretic tools for complex network comparison. Physical Review X. 2016;6:041062.

[27] De Domenico M, Nicosia V, Arenas A, Latora V. Structural reducibility of multilayer networks. Nature Communications. 2015;6:6864.

[28] Benjamini Y, Hochberg Y. Controlling the false discovery rate: a practical and powerful approach to multiple testing. Journal of the Royal Statistical Society B. 1995;57:289–300.

[29] Neale MC, Hunter MD, Pritikin JN, et al. OpenMx 2.0: extended structural equation and statistical modeling. Psychometrika. 2016;81:535–549.

[30] Neale MC, Cardon LR. Methodology for Genetic Studies of Twins and Families. Springer Netherland, 2013.

[31] Rijsdijk FV, Sham PC. Analytic approaches to twin data using structural equation models. Briefings in Bioinformatics. 2002;3:119–133.

[32] Falconer DS, Mackay TFC. Introduction to Quantitative Genetics. 4th ed. Longman, 1996.

[33] Blondel VD, Guillaume JL, Lambiotte R, Lefebvre E. Fast unfolding of communities in large networks. Journal of Statistical Mechanics. 2008;P10008.

[34] Mucha PJ, Richardson T, Macon K, Porter MA, Onnela JP. Community structure in time-dependent, multiscale, and multiplex networks. Science. 2010;328:876–878.

[35] Meilă M. Comparing clusterings—an information based distance. Journal of Multivariate Analysis. 2007;98:873–895.

[36] Markello RD, Arnatkeviciute A, Poline JB, et al. Standardizing workflows in imaging transcriptomics with the abagen toolbox. eLife. 2021;10:e72129.

[37] Ashburner M, Ball CA, Blake JA, et al. Gene Ontology: tool for the unification of biology. Nature Genetics. 2000;25:25–29.

[38] Raudvere U, Kolberg L, Kuzmin I, et al. g:Profiler: a web server for functional enrichment analysis and conversions of gene lists (2019 update). Nucleic Acids Research. 2019;47:W191–W198.

[39] Battiston F, Nicosia V, Chavez M, Latora V. Multilayer motif analysis of brain networks. Chaos. 2017;27:047404.

[40] De Domenico M, Solé-Ribalta A, Cozzo E, et al. Mathematical formulation of multilayer networks. Physical Review X. 2013;3:041022.

[41] Lancichinetti A, Fortunato S. Consensus clustering in complex networks. Scientific Reports. 2012;2:336.

[42] Vaiana M, Muldoon SF. Multilayer brain networks. Journal of Nonlinear Science. 2020;30:2147–2169.

